# Cell-intrinsic and extrinsic factors influence the axonal development program of postnatal dopamine neurons

**DOI:** 10.64898/2026.12.01.770676

**Authors:** Raphaëlle Denis, Alex Tchung, Consiglia Pacelli, Amandine Even, Marie-Josée Bourque, Louis-Éric Trudeau

## Abstract

Dopamine (DA) neurons from the substantia nigra pars compacta (SNc) are particularly vulnerable because of multiple factors linked to their physiology and morphology. One of these factors is their complex axonal domain containing large numbers of release sites, which can place a metabolic burden on these neurons due to high energy demands. A better understanding of the fundamental mechanisms driving the exuberant axonal development of these neurons, causing higher vulnerability, could help identify novel neuroprotective strategies for Parkinson’s disease (PD). In the present study, we used an *in vitro* model of primary mouse postnatal DA neurons to examine cell-intrinsic and cell-extrinsic factors that regulate axonal and dendritic development. We compared SNc DA neurons to ventral tegmental area (VTA) DA neurons, a population of neurons known to be generally more resilient and endowed with a less complex axon. We find that the rate of axonal growth is elevated in SNc compared to VTA neurons during the first few days *in vitro* (DIV), associated with the establishment of a larger number of axonal growth cones. Activity-dependent mechanisms are at play, as inhibiting pacemaker firing reduced the axonal development of both SNc and VTA DA neurons. Contact-dependent and secreted signals provided by glial cells were also found to act as key regulators of axonal complexity at this early postnatal stage. Taken together, these results suggest that SNc and VTA DA neurons partially share a common developmental program driving axonal complexity, with cell-extrinsic factors acting as key regulators.

## Introduction

The development of the axonal domain of neurons is likely to be driven by a complex interplay between an intrinsic developmental program and multiple extracellular cues and signals induced by cell-cell interactions. The axonal arbor of mesencephalic dopamine (DA) neurons is particularly striking, as these neurons are endowed with a highly branched axonal domain covering large sectors of the striatum and containing a high density of axonal release sites (Gauthier et al., 1999; Matsuda et al., 2009; Trudeau and Denis, 2025). DA neurons of the substantia nigra pars compacta (SNc), known for their role in the control of voluntary movements through the nigrostriatal pathway, are particularly distinctive in this respect. Both *in vitro* and *in vivo*, SNc DA neurons possess a 2-3-fold larger axonal arbor compared to DA neurons of the nearby ventral tegmental area (VTA) (Pacelli et al., 2015; Giguère et al., 2019). Importantly, the axonal complexity of DA neurons has been hypothesized to represent a critical determinant of their vulnerability in Parkinson’s disease (PD). This is likely to be due to the tight links between axonal complexity, the number of neurotransmitter release sites, bioenergetic requirements and the related oxidative stress (Parent and Parent, 2006; Pissadaki and Bolam, 2013; Pacelli et al., 2015; Giguère et al., 2018). Greater insight into the cellular and molecular mechanisms driving axonal complexity in DA neurons may lead to a better understanding of the origin of the vulnerability of SNc DA neurons and of other neuronal populations affected in PD. The other populations of neurons affected in PD share some characteristics, for example they also possess highly developed axonal arbor.

Several guidance cues and trophic/growth factors have been identified as regulating the axonal development and pathfinding of DA neurons. Studies manipulating some of these proteins have confirmed the implication of many classical axon guidance families such as netrin-1, slits, semaphorins and ephrins. Spatiotemporal regulation of these factors and their respective receptors ensure the proper course of DA neuron axons across the diencephalon and telencephalon (Van den Heuvel and Pasterkamp, 2008; Prestoz et al., 2012; Hegarty et al., 2013). However, contrarily to axon guidance signals, very little is presently known regarding the mechanisms implicated in axonal branching in DA neurons, and in particular in the differential axonal branching of SNc and VTA DA neurons. A role for glutamate release by developing DA neurons has been suggested (Schmitz et al., 2009; Fortin et al., 2012; Kouwenhoven et al., 2020).

In the present study, we evaluated the implication of several extrinsic and intrinsic mechanisms with the potential to influence axonal growth of SNc and VTA DA neurons. We find that postnatal DA neurons are electrically active at early time points and that pacemaker firing promotes axonal growth. We also find that glial cells play a key role as a permissive factor promoting axonal growth and branching by postnatal DA neurons, with a contribution of both cell-cell interactions and secreted factors. Finally, the presence of target striatal neurons was not found to be required to drive axonal growth at this initial stage. A better grasp of the mechanisms involved in axonal branching could help in the development of optimized protocols for cell transplantation approaches for Parkinson’s disease. Understanding these mechanisms is crucial to produce competent DA neurons and help promote the maturation, axonal development and connectivity of these neurons in the new environment they are transplanted in.

## Materials and methods

### Animals

For cell culture, DAT-Ires-Cre mice (#006660, The Jackson Laboratory; RRID:IMSR_JAX:006660; (Bäckman et al., 2006)) were crossed with Ai9/tdTomato mice (#007905, The Jackson Laboratory; RRID:IMSR_JAX:007905; (Madisen et al., 2010)), so that all neurons expressing the DA transporter (DAT) also expressed the tdTomato fluorescent red protein. For RNA sequencing, the TH-GFP transgenic mouse line TH-EGFP/21-31, which expresses the enhanced green fluorescent protein (eGFP) gene under control of the tyrosine hydroxylase (TH) promoter, was used (Matsushita et al., 2002). All mouse lines were on a C57BL/6J background. All experiments involving animals were conducted following the Guide to Care and Use of Experimental Animals of the Canadian Council on Animal Care. The protocols used were approved by the animal ethics committee (CDEA) of the Université de Montréal (protocol #22109). Animals were housed at a constant temperature (21°C) and humidity (60%), under a fixed 1Sight/dark cycle and free access to food and water.

### Primary cell cultures

Primary neuron cultures were prepared from DAT-Ires-Cre x Ai9 P0-P3 pups and laid on a monolayer of cortical glia from C57BL/6J mice (#000664, The Jackson Laboratory; RRID:IMSR_JAX:000664), unless mentioned otherwise. All cultures were prepared from multiple animals and cells were pooled for seeding. In total, approximately 270 mouse pups were used for the cultures.

#### Glial cell monolayer culture

A glial cell monolayer was prepared as described in a detailed protocol available (Denis et al., 2026a), see also (Fasano et al., 2008). Briefly, pups were cryoanesthetized (non-responsive to paw pressing), then after the brain extraction and tissue microdissection, cells were enzymatically digested and mechanically dissociated prior to seeding in flasks. The following day, a cold passage was performed to purify the culture and isolate mostly astrocytes. Approximately a week after, glial cells were transferred at the selected concentration onto the desired cell culture substrate. In the present work, multiple brain regions were used as a source of glial cells: cortex, striatum, substantia nigra (SN) and VTA. The concentrations and volumes used for the different cell culture substrates are summarized in Table 1.

**Table 1:** Cell concentrations and volumes used for cell culture substrates.

|  | Glia culture |  | Neuron culture |  |
|  | [cells/mL] | Volume | [cells/mL] | Volume |
|---|---|---|---|---|
| Coverslips | 100 000 | 180 uL | Variable | 65 uL |
| 96-well plate | 30 000 | 200 uL | 50 000 | 200 uL |
| Ibidi Quad chamber | 100 000 | 300 uL | 30 000 | 300 uL |
| Ibidi 35 mm chamber | 100 000 | 400 uL | 50 000 | 400 uL |

#### Neuronal culture

The neuronal culture was prepared as described in a detailed protocol available (Denis et al., 2026b), see also (Fasano et al., 2008). Pups were cryoanesthetized (non-responsive to paw pressing), then after the brain extraction and the microdissection, cells were enzymatically digested and mechanically dissociated following which the cells were pelleted and re-suspended at the desired concentration to be seeded on the chosen cell culture substrate. Patch-clamp experiments were performed using SNc and VTA DA neurons cultures (120 000 cells per mL) prepared on coverslips. For neuronal co-culture experiments, the final concentration seeded was 200 000 cells per mL from which half were SN or VTA cells and half from the dorsal or ventral striatum, with DAT-Ires-Cre x Ai9 mice. SN and VTA were also seeded alone at a final concentration of 100 000 and 200 000 cells per mL to assess whether cell density could influence the results. Based on unpublished observations suggesting that striatal neurons survive better without EMEM, these cultures were exceptionally done in Neurobasal supplemented medium, without EMEM. In other experiments, to assess the physical and trophic influence of glial cells on neuronal growth, SNc and VTA DA neurons were cultured without a glial cell monolayer, but with glial-conditioned medium. This conditioned medium was prepared with the medium collected from glial cell cultures mentioned above. Approximately one week after seeding in flasks, the medium was collected, which coincided with the neuronal culture. The harvested medium was mixed to obtain 2/3 of Neurobasal supplemented medium and 1/3 of the conditioned medium. For live imaging, we used either Ibidi 35 mm Quad chambers (#80416, Ibidi) or Ibidi standard 35 mm chambers (#81156, Ibidi), the concentrations and volumes used are summarized in Table 1. These conditions made it possible to obtain a good selection of isolated DA neurons during live imaging.

### Pharmacological treatments

For experiments performed with tetrodotoxin (TTX), recombinant Brain-Derived Neurotrophic Factor (Bdnf) and recombinant netrin-1 (Figs. 3F-I and 4A-I), cells were plated in 96-well plates (#89626, ibiTreat surface, Ibidi). The experiments with combined treatment with TTX and Bdnf (Figs 4J-L), were performed using glass coverslips. The TTX (#T-550, Alomone Lab) stock was prepared in sterile water, and the final working concentration was 1 µM. Recombinant Bdnf (#248-BDB-005, R&D System/Biotechne) stock was prepared in sterile water, and cells were treated at 50 ng/mL. The recombinant netrin-1 (#1109-N1-025, R&D System/Biotechne) stock was prepared in sterile phosphate-buffered saline (PBS), and the final concentration was at 100 ng/mL. The control condition for Bdnf and netrin-1 treatments were combined because, for some experiments, it was not possible to include both sterile water and sterile PBS condition in the same 96-well plate due to insufficient space. All treatments were added on the day of the neuronal culture (0 Day *In Vitro* (DIV)), and cultures were fixed at 3 DIV.

### Cell sorting

After the centrifugation step, as mentioned in the neuronal culture protocol, the cells were resuspended in a solution of PBS with 1% fetal bovine serum (FBS) and filtered in a 70 µm cell strainer. SNc and VTA DA neurons from DAT-Ires-Cre x Ai9 and TH-GFP mice were isolated by fluorescence-activated cell-sorting (FACS) cell-sorter (3-lasers BD FACSAria Illu (RRID:SCR_016695), FACSDIVA version 8.0.1 (RRID:SCR_001456)), due to their endogenous fluorescence (tdTomato or GFP). For each experiment, a control population of mesencephalic cells without any fluorescence (C57BL/6J mice) was included to help adjust the gating of the tdTomato and GFP positive cells. The collected neurons were seeded at 3 000 neurons per coverslip in all experiments involving FACS sorting.

### Patch-clamp recordings

Whole-cell patch-clamp recordings were carried out using SN and VTA cell cultures prepared on coverslips. The red fluorescence of tdTomato expressed in DA neurons from DAT-Ires-Cre x Ai9 mice was used to identify the neurons to be recorded. The cultures were used at 3 DIV. Recordings were performed using borosilicate pipettes (5 MΩ) filled with a potassium methyl sulfate intrapipette solution containing (in mM): 145 KMeSO4, 0.1 EGTA, 2 ATP (Mg salt), 0.6 GTP (Tris salt), 10 HEPES, 10 NaCl, 10 phosphocreatine, at a pH of 7.35 and 300-305 osmolarity. A voltage gap-free protocol was used to measure membrane potential. 2 mV pulses at 20 Hz were used during membrane resistance testing. The signal was amplified using the Patch Clamp PC-505 amplifier, captured and analyzed using Clampex11 (pClamp) software. Coverslips were gravitationally perfused at a controlled rate (1 mL/min) with a physiological saline solution composed of (in mM): 140 NaCl, 5 KCl, 2 MgCl_2_, 2 CaCl_2_, 10 HEPES, 6 sucrose, 10 D-glucose. This physiological saline solution was perfused for at least two minutes and then TTX (#T-550, Alomone Lab) (1 µM) was used to block sodium channels and therefore action potentials, for a minimum of two minutes.

### Immunocytochemistry

Cultures were fixed at 3 DIV for 30 min with cold 4% paraformaldehyde (PFA; in PBS, pH 7.4), permeabilized with 0.1% Triton X-100 during 20 min, and nonspecific binding sites were blocked with 10% bovine serum albumin (BSA) for 10 min. Primary antibodies were incubated overnight: rabbit anti-TH (#AB152, Millipore, RRID:AB_390204, 1:2000), chicken anti-MAP2 (#AB5392, Abcam, RRID:AB_2138153, 1:5000, pre-diluted 1:4), mouse anti-Syt1 (#105 011, Synaptic System, RRID:AB_88783, 1:1000) and chicken anti-NeuN (#ABN91, Millipore, RRID:AB_11205760, 1:2000). These were subsequently detected using Alexa-Fluor-488-conjugated (#A-11039, ThermoFisher, RRID:AB_2534096), Biotium CF-488-conjugated (#20020, Cedarlane, RRID:AB_10559185), Alexa-Fluor-546-conjugated (#A-11010, ThermoFisher, RRID:AB_2534077) or Alexa-Fluor-647-conjugated (#A-21235, ThermoFisher, RRID:AB_2535804) secondary antibodies at a dilution of 1:500 along with DAPI (#D9542, Sigma, 1 mg/mL, 1:1000) for 1h. For coverslips, after the secondary antibody step and the required washes, the coverslips were mounted on microscope slides (#12550143, Fisherbrand) using Fluoromount-G mounting medium (#0100-01, Southern Biotechnology).

### Confocal imaging

Immunocytochemistry images were acquired using a Nikon AX-R automated point-scanning confocal microscope (Nikon) with a S Plan Fluor LWD 20X objective (0.7 NA) at a 1024x1024 resolution in resonant mode. Images used to prepare figures were acquired using a 20X (0.7 NA) or 40X (0.95 NA) objective at a 2048x2048 resolution in Galvano mode. For time-lapse imaging of axon growth kinetics, live cell imaging video microscopy was performed for 20 h with an image taken every 2 min (**Video 1**). These experiments were performed on low-density cultures. An initial smaller subset of recordings was acquired with an epifluorescence Nikon Ti2-E inverted microscope (Nikon, RRID:SCR_021068) and an Okolab stage top environmental chamber (Okolab). Most time-lapse recordings were obtained using a Nikon AX-R automated point-scanning confocal microscope (Nikon) and a STX stage top incubator (Tokai Hit).

### Confocal image analysis

Images of all channels were cropped, to exclude the edges and have the same dimensions, and denoised with NIS-Elements Advanced Research from Nikon (RRID:SCR_027181). The majority of the morphological parameters evaluated were derived from objects selected by thresholding, after which they were skeletonized to measure the length of the axonal and dendritic arbor of DA neurons. The total number of TH+ neurons, the number of TH+ neurons with an arbor and the number of DAPI+ cells were counted. The count of TH+ neurons with an arbor was used to calculate the axonal and dendritic arbor per DA neuron. In cases where we only represented the count of TH+ neurons with an arbor, we validated that the count was representative of the total count of TH+ neurons in order to avoid redundancy. This process was semi-automated using batch analysis (NIS-Elements Advanced Research, Nikon, RRID:SCR_027181). The analysis pipeline (GA3) for the analysis is available on GitHub (https://github.com/Louis-EricTrudeau/Trudeau-lab/tree/main/Denis-2026).

A manual analysis was performed using Fiji (RRID:SCR_002285) to quantify the number of axonal endpoints including growth cones. This was performed from the first frame of the time-lapse at 3 DIV, for SNc and VTA DA neurons. All the neurons were labelled with the dendritic marker MAP2 and with TH, allowing to distinguish dendrites from axons. We categorized the endpoints in two categories: growth cone (hand-like shape) and straight endpoint. From a random selection of cropped sections of images, the number of axons of DA neurons for the normal condition and the condition without glia but with conditioned media (**Fig. 5**), was manually and independently counted by two experimenters, who were blinded to the experimental conditions.

Axonal complexity was estimated using a Sholl analysis (Ferreira et al., 2014; Arshadi et al., 2021). For this, the first frame was extracted from the analyzed time-lapses and the raw images. Using the raw images, the soma was traced and saved as a ROI. The skeleton was next pre-processed using the dilate command in Fiji. If any artefacts/debris were detected, they were removed from the skeleton for the Sholl analysis. Concentric circles were positioned at an interval of 5 µm, starting at 20 µm from the center of the ROI (the soma).

For the quantification of time-lapse series, video microscopy images were analyzed with a Fiji macro to be able to measure the length of the arbor at each frame. To calculate the total length of arborization, we took the average branch length multiplied by the number of branches. The images were cleaned using the “analyse particles” function, then binarized. The neurites were selected by thresholding and measured using the skeletonize function. The analysis pipeline used is available on GitHub (https://github.com/Louis-EricTrudeau/Trudeau-lab/tree/main/Denis-2026).

### RNA sequencing

P0-P2 TH-GFP transgenic mice were used to isolate DA neurons from the SNc and the VTA by FACS (see Cell sorting section). After cell isolation, the neurons were kept in Trizol (Qiagen) until the RNA extraction was done with the RNeasy Mini Kit (Qiagen) according to the manufacturer’s instructions. RNA concentration and purity were measured using the Qubit (Thermo Scientific) and the 2100 Bioanalyzer (Agilent Technologies) was used to assess RNA quality. The transcriptome libraries were generated from three independent samples of VTA or SNc DA neurons with a poly-A selection using the TruSeq Stranded RNA library preparation kit (Illumina). Samples were sequenced on the HiSeq 2000 (Illumina), generating around 15 M paired-end 100 bp reads per sample. Data were analyzed using DESeq2 software with the Wald-test (Love et al., 2014). The raw counts for each replicate of the RNA sequencing are available in the Supporting information section.

### Statistical analyses

The data are presented as mean ± standard error of the mean (SEM) unless mentioned otherwise. No sample size calculation was performed a priori. As is customary in the field for such primary culture experiments (Ducrot et al., 2021), experiments were performed from at least three independent cultures, each including several independent coverslips or wells (in the case of a multi-well plate), in each condition. Each culture included a certain degree of diversity as several mouse pups were pooled for each culture. To account for inter-culture variations, the data were normalized to the control group of VTA DA neurons for the graphs showing the count of TH+ neurons, axon length/TH+ neuron, dendrite length/TH+ neuron and DAPI+ cell counts. The statistical tests used are mentioned in the legend of the figures and were carried out using GraphPad Prism 10 (*p<0.05; **p<0.01; ***p<0.001; ****p<0.0001). The Shapiro-Wilk test was performed to assess data normality. In the case of two-way ANOVA analysis, when the normality assumption was not met, post-hoc comparisons from two-way ANOVA analysis were compared to the non-parametric Mann-Whitney U tests with a Bonferroni correction, for the same comparisons. If the conclusions were comparable, the two-way ANOVA was maintained. If the conclusions were different, the non-parametric Mann-Whitney U tests with a Bonferroni correction were used. All the data and statistical tests details are available in the Supporting Information document.

## Results

### The initial growth rate of neuronal processes is linear and faster in SNc compared to VTA DA neurons

We compared the arbor development of postnatal SNc (**Figs. 1A-B**) and VTA (**Figs. 1C-D**) mouse DA neurons, identified by the selective expression of the red fluorescent protein, tdTomato. In this primary culture system, in which postnatal neurons grow on top of a pre-established cortical glial cells layer, the neurons show strong tyrosine hydroxylase (TH) immunoreactivity, a clearly defined somatodendritic domain, identified by microtubule-associated protein 2 (MAP2) immunostaining, and a complex axonal domain, typically initiated from a primary dendrite and endowed with axonal varicosities containing vesicular proteins such as synaptotagmin 1 (Syt1) (**Figs. 1A-D**). Initial time-lapse imaging experiments monitored tdTomato fluorescence over a period of 20 h, thus allowing to track global growth of neuronal processes during the first 3 DIV. The time-lapses revealed motile axonal processes, though phototoxicity may have hampered growth mechanisms (**Video 1**). We opted not to pursue the analysis of arbor growth dynamics during time-lapse imaging due to the possibility of growth interference by phototoxicity mechanisms (Icha et al., 2017) (**Fig. S1)**. Instead, we quantified only the first image acquired from each time-lapse video obtained at 0, 1, 2 and 3 DIV to estimate the net arbor growth rate (**Fig. 1E**). We found that the overall rate of arbor growth by SNc DA neurons was almost two-fold faster compared to VTA DA neurons, as estimated by slope values (SNc: 63.07 ± 4.34 µm/h; VTA: 35.64 ± 2.95 µm/h) (**Fig. 1E**). This observation is compatible with previous work showing that SNc DA neurons establish a more extensive axonal arbor compared to VTA DA neurons, both *in vitro* and in the intact mouse brain (Pacelli et al., 2015; Giguère et al., 2019). All further comparisons were performed at 3 DIV considering the robust difference between the axonal arbor of SNc and VTA DA neurons at this time point (**Fig. 1F**).

**Figure 1:**
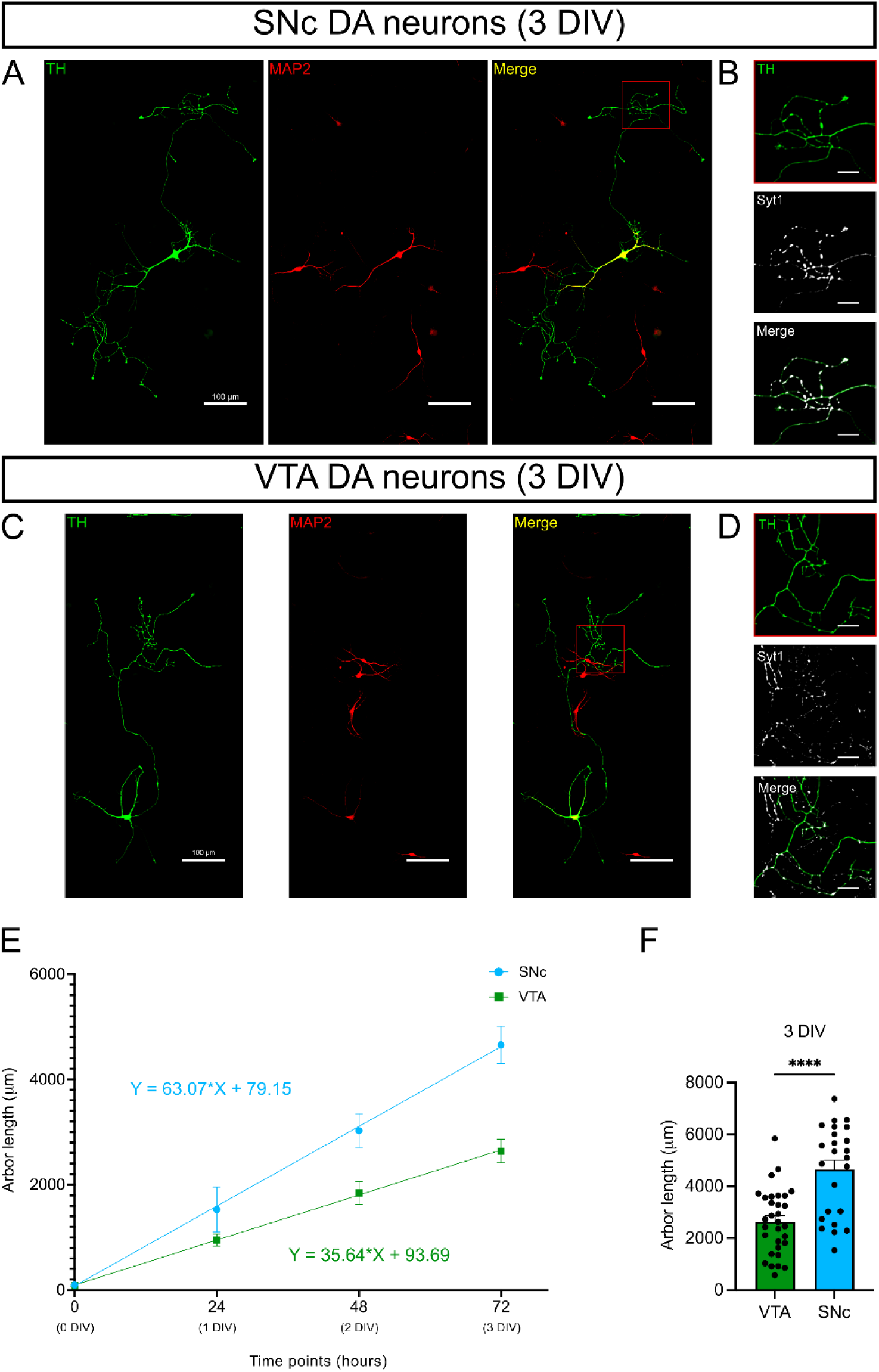
Axonal growth rate is faster in SNc DA neurons compared to VTA DA neurons. **A-D)** Representative immunofluorescence images showing tyrosine hydroxylase (TH) (green), and microtubule-associated protein 2 (MAP2) (red). **B, D)** The magnified insets illustrate a region from an axonal field containing multiple synaptotagmin 1-positive (Syt1) (white) axonal varicosities. The top panels show substantia nigra pars compacta (SNc) dopamine (DA) neurons **(A-B)** while the lower panels show ventral tegmental area (VTA) DA neurons **(C-D)** at 3 days *in vitro* (DIV). Scale bar for A and C: 100 µm. Scale bar for B and D: 20 µm. **E**) Quantification of mean neurite length per neuron (isolated neurons) in µm at 0-1-2-3 DIV in both populations. Data points represent mean ± SEM. **F**) Comparison of the mean arbor length between VTA and SNc DA neurons at 3 DIV from panel E. Data points represent individual neurons; bars show the mean ± SEM. Statistics: Unpaired two-tailed Student’s t test; ****p <0.0001. 0 DIV: VTA=32 neurons, SNc=28 neurons; 1 DIV: VTA=18, SNc=4; 2 DIV: VTA=25, SNc=13; 3 DIV: VTA=31, SNc=24.

### SNc DA neurons show increased axonal arbor complexity and a higher number of growth cones compared to VTA DA neurons

A larger axonal arbor size could result from greater complexity (i.e. more branching) or from longer axonal processes. To distinguish between these two hypotheses, we performed a Sholl analysis and a manual count of arbor endpoints (**Fig. 2A**). The number of intersections as a function of the distance from the soma detected in the Sholl analysis profile, presented as the area under the curve (AUC) (**Fig. 2B**), revealed that SNc neurons show increased arbor complexity compared to VTA DA neurons (AUC, 2771 ± 1004 for SNc vs 1595 ± 184.9 for VTA neurons) (**Fig. 2C**). In line with these results, we counted 47% more total endpoints in the arbor of SNc neurons compared to VTA neurons (SNc: 25.33 ± 2.105; VTA: 17.21 ± 1.627) (**Fig. 2D**). Two types of arbor endpoints were counted: typical growth cone shapes or straight endpoints, also known as collapsed growth cones (Kapfhammer and Raper, 1987; Raper and Kapfhammer, 1990) **(Fig. 2A, right image)**. Standard growth cones are known to be more active compared to straight endpoints, therefore likely to consume more energy. The proportion of each type of endpoints was similar for SNc and VTA DA neurons, with approximately 64% of growth cones and 36% of straight endpoints (**Fig. 2E**). Taken together, these data confirm that SNc DA neurons are endowed with a more complex and ramified arbor compared to VTA DA neurons.

**Figure 2:**
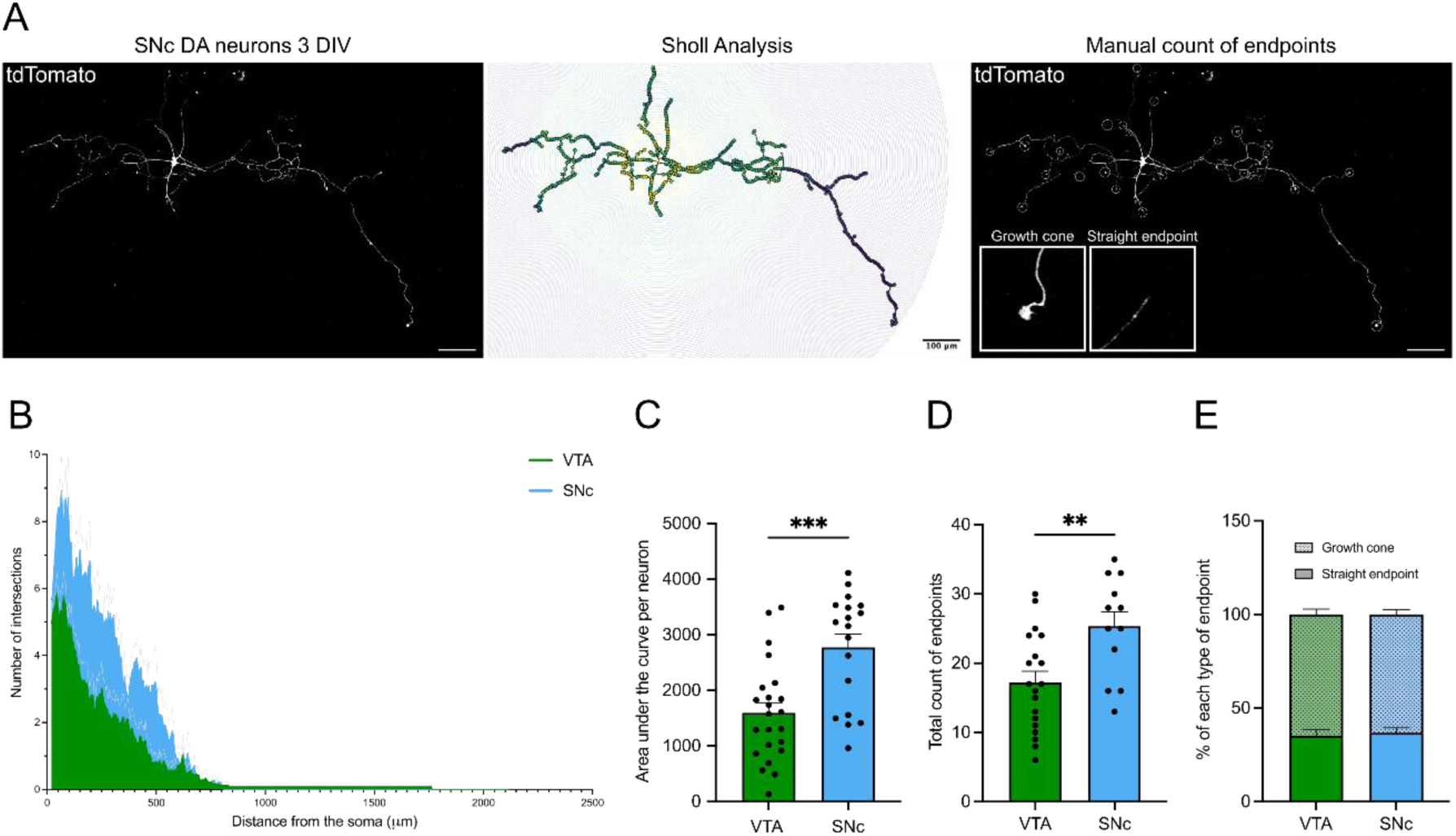
SNc DA neurons show increased axonal arbor complexity and a higher count of growth cones and endpoints compared to VTA at 3 DIV. A) Left: Representative image of a tdTomato+ substantia nigra pars compacta (SNc) dopamine (DA) neuron at 3 days *in* vitro (DIV). Middle: Example of a Sholl Analysis, 5 µm intervals of concentric circles, starting at 20 µm from the center of the cell body. Right: Example of the same neuron for the endpoint manual count with zoom of endpoints. Scale bar: 100 µm. B) Average number of intersections over the length of the arbor (µm) for ventral tegmental area (VTA) (green) and SNc (blue) DA neurons. Colored lines show the mean and gray lines the SEM. C) Area under the curve (AUC) of the graph in B. Data points represent individual neurons, VTA=23 & SNc=18 from 6 independent cultures; bars show the mean ± SEM. Statistics: Unpaired two-tailed Student’s t test; ***p=0.0003. D) Total endpoint count (both types combined). Data points represent individual neurons, VTA=19 & SNc=12 from 6 independent cultures. Statistics: Unpaired two-tailed Student’s t test; **p=0.0046. **E**) Proportion of each type of endpoint (growth cone shape or straight endpoint); bars show the mean ± SEM.

### Activity-dependent mechanisms influence the axonal development of postnatal DA neurons

Previous work in other neuronal types has established that neuronal firing can promote axonal growth (Ming et al., 2001; Spitzer, 2006; Ibarretxe et al., 2007; Goldberg, 2012). Pacemaking firing is a distinctive characteristic of midbrain DA neurons. However, little is known about when they start to be electrically active and whether early electrical activity contributes to axon growth in these neurons (Tepper et al., 1990; Ferrari et al., 2012). Patch-clamp recordings were first used to examine the electrical activity of SNc and VTA DA neurons at 3 DIV. Many of the neurons were found to be spontaneously active (**Fig. 3A**). The proportion of active neurons (basal firing frequency > 0.1 Hz) was 52.2% for SNc DA neurons and 64% for VTA DA neurons (Data not shown). The resting membrane potential of the electrically active DA neurons was similar between the two populations (SNc: -40.33 ± 1.20 mV; VTA: -39.56 ± 0.98 mV) (**Fig. 3B**). Similarly, the basal firing rate was not significantly different for SNc and VTA DA neurons (SNc: 2.263 ± 0.693 Hz; VTA: 1.984 ± 0.488 Hz) (**Fig. 3C**). As expected, the voltage-dependent sodium channel blocker tetrodotoxin (TTX; 1 µM) blocked firing in both populations (**Fig. 3A**). The resting membrane potential was also slightly but significantly decreased by TTX (**Figs. 3D-E**).

**Figure 3:**
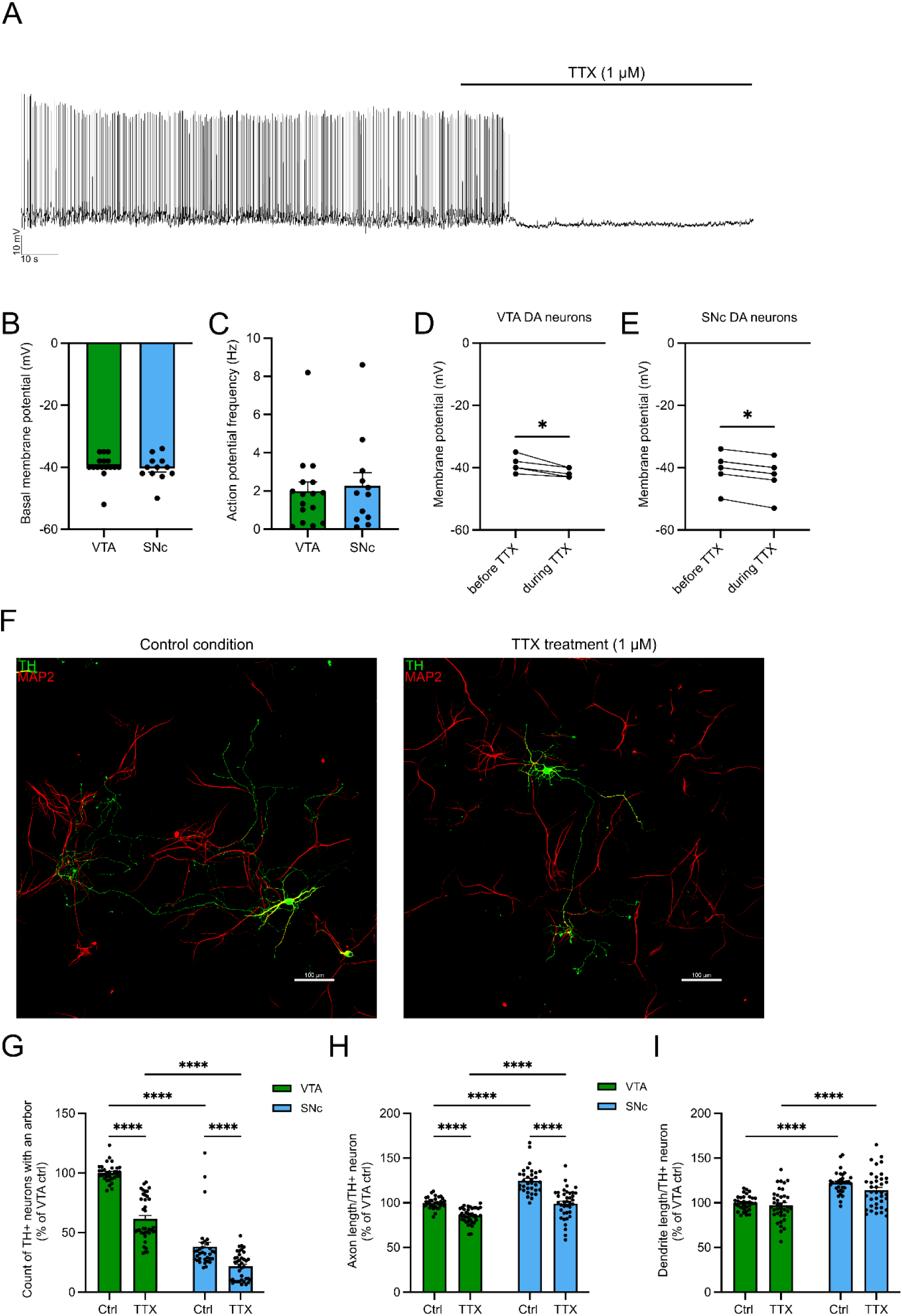
Blocking firing with TTX reduces the axonal arborization of DA neurons. **A**) Representative whole-cell patch-clamp recording from 3 days *in vitro* (DIV) substantia nigra pars compacta (SNc) dopamine (DA) neuron. Tetrodotoxin (TTX, 1 µM) was added after 2 min of recording. **B**) Basal membrane potential (mV) of all active ventral tegmental area (VTA) and SNc DA neurons during the baseline period. Data points represent individual neurons, VTA=16 & SNc=12 from 2 independent cultures. Statistics: Mann-Whitney U test; p=0.4008; Not significant (Ns). **C**) Basal firing rate (Hz) of VTA and SNc DA neurons. Data points represent individual neurons, VTA=16 & SNc=12 from 2 independent cultures. Statistics: Mann-Whitney U test; p=0.9454; Ns. **D, E**) Average membrane potential (mV) of electrically active neurons before and during TTX for VTA (**D**) and SNc (**E**) DA neurons. Data points represent individual neurons; VTA=5 & SNc=7 from 2 independent cultures. Statistics: VTA: Student’s paired t-test; *p=0.0186; SNc: Wilcoxon matched pairs signed rank test; *p=0.0156. **F**) Representative images of tyrosine hydroxylase (TH) (green) and microtubule-associated protein 2 (MAP2) (red) immunoreactivity of SNc DA neurons at 3 DIV in control condition (left) and after TTX treatment (1 µM) (right), cells were treated at 0 DIV. Scale bar: 100 µm. **G**) Number of TH+ neurons with an arbor per well normalized by the VTA control condition after treatment with TTX or vehicle. Data points represent the normalized number of TH+ neurons per well; VTA=33-38 & SNc=33-38 from 3 independent cultures. Statistics: two-way ANOVA with Sidak post hoc test; ****p <0.0001. **H**) Mean axon length per neuron normalized by the VTA control condition after treatment with TTX or vehicle. Data points represent the normalized mean axon length per neuron per well; VTA=33-38 & SNc=33-38 from 3 independent cultures. Statistics: two-way ANOVA with Sidak post hoc test; ****p <0.0001. **I**) Mean dendrite length per neuron normalized by the VTA control condition after treatment with TTX or vehicle. Data points represent the normalized mean dendrite length per neuron per well; VTA=33-38 & SNc=33-38 from 3 independent cultures. Statistics: two-way ANOVA with Sidak post hoc test; ****p <0.0001, *p <0.05. In all graphs the total length of arbor per coverslip is normalized by the number of TH+ neurons with an arbor. In B, C, G, H, I graphs, bars show the mean ± SEM.

Next, we assessed the influence of TTX (1 µM) on axon and dendritic growth (**Fig. 3F**). TTX was applied at the time of plating (0 DIV), and the neurons were examined at 3 DIV. Cultures treated with TTX showed a significant decrease in the number of TH+ neurons (**Fig. 3G**). A two-way ANOVA revealed that there was a statistically significant interaction between the effects of the treatment and neuronal population (F (1, 138) = 17.84, p <0.0001), with a decrease of 43% for SNc and 38.5% for VTA neurons (**Fig. 3G**). There was also a small decrease in the total number of DAPI+ cells (6.5% for VTA and 10.7% for SNc) (**Fig. S2A**), which could perhaps result from the loss of neurons. TTX also caused a decrease in axonal arbor length by 14.3% for VTA neurons and by 20.5% for SNc DA neurons (**Fig. 3H**). A statistically significant interaction between the effects of the treatment and neuronal population on the axonal arbor was observed in the two-way ANOVA analysis (F (1, 138) = 7.133, p= 0.0085), compatible with the observation of a larger relative effect of TTX on axon arbor size for SNc neurons. Although SNc DA neurons were found to have a larger dendritic arbor size compared to VTA DA neurons, this parameter was not significantly changed by TTX (**Figs. 3F, 3I**). Taken together, these findings reveal that electrical activity influences axonal arbor growth and DA neurons survival.

### Both Bdnf and netrin-1 enhance the axonal development of postnatal DA neurons

The impact of firing on axon growth can be hypothesized to result from the activity-dependent autocrine secretion of growth factors such as Bdnf or netrin-1, that are known to be produced and released by DA neurons (Cheng et al., 2011; Jasmin et al., 2020). One of the netrin-1 receptors, Dcc (Deleted in Colorectal Cancer), is known to be highly expressed in DA neurons from the ventral part of the SNc, where the neurons are the most vulnerable in PD (Reyes et al., 2013), and perhaps one of the most arborized. Bulk RNAseq of early postnatal SNc and VTA DA neurons revealed that *Dcc* is expressed at higher levels in SNc DA neurons compared to the VTA, with similar expression of netrin-1 (*Ntn1*). Similarly, *Bdnf* mRNA levels were higher in the SNc than in the VTA, with a comparable expression of its TrkB receptor (*Ntrk2*) (**Fig. 4A**) (Reyes et al., 2013). To test this possibility, we treated neurons with Bdnf or netrin-1 on the day of plating the neurons and examined the effect on morphology and survival of the neurons at 3 DIV (**Fig. 4B**).

**Figure 4:**
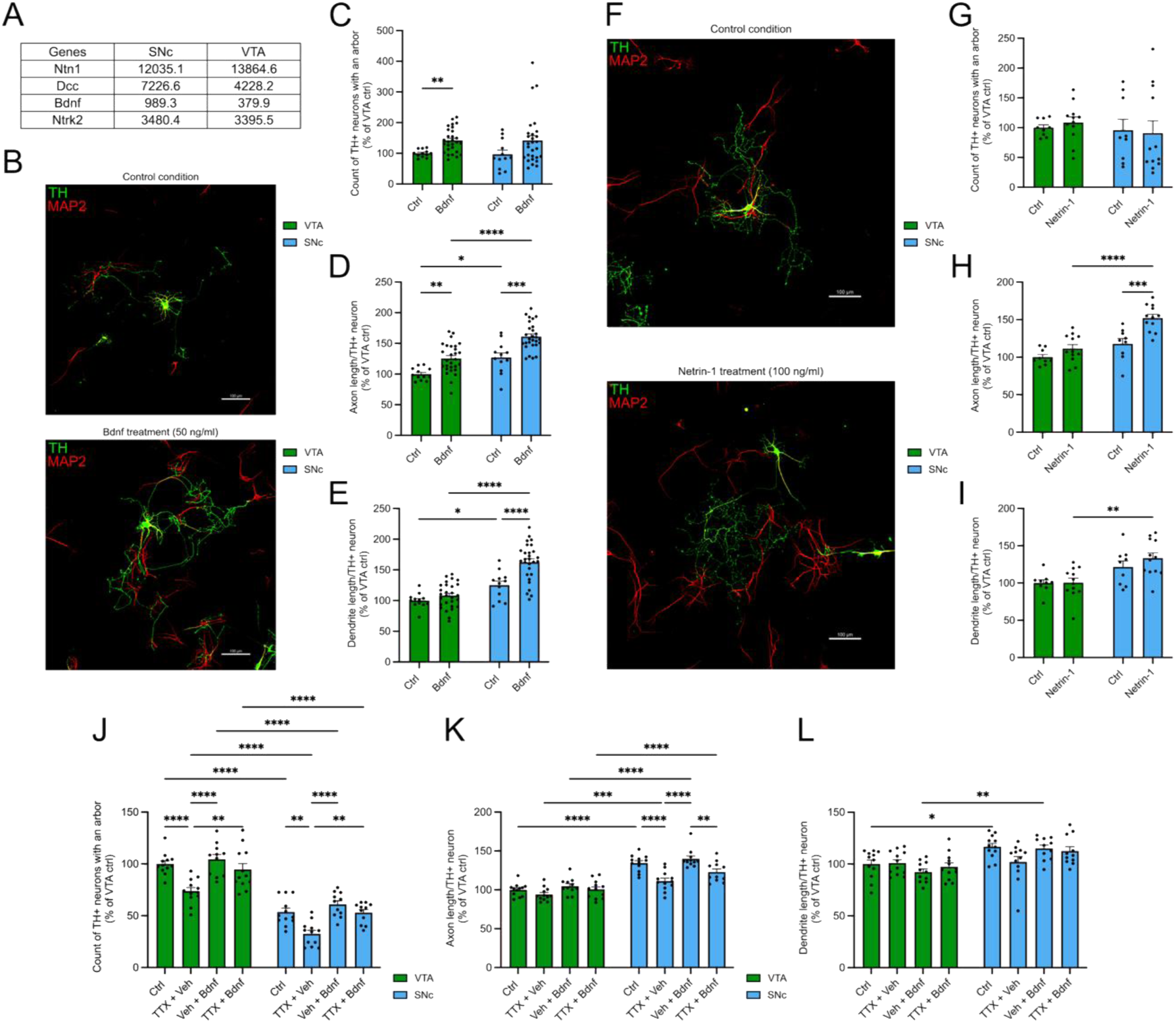
Bdnf and netrin-1 promote the axonal growth of DA neurons. **A**) Relative mRNA levels (raw read counts; fragments per kilobase of transcript per million mapped reads (FPKM)) from a bulk transcriptomic analysis of P0-P2 FACS-isolated dopamine (DA) neurons for brain-derived neurotrophic factor (Bdnf), neurotrophic receptor tyrosine kinase 2 (Ntrk2), netrin-1 (Ntn1) and deleted in colorectal cancer (Dcc). **B**) Representative immunofluorescence images of tyrosine hydroxylase (TH) (green) and microtubule-associated protein 2 (MAP2) (red) signals for 3 days *in vitro* (DIV) substantia nigra pars compacta (SNc) DA neurons under control condition (top) and after Bdnf treatment (50 ng/mL) (bottom), cells were treated at 0 DIV. Scale bar: 100 µm. **C**) Number of TH+ neurons with an arbor per well normalized by the ventral tegmental area (VTA) control condition after treatment with vehicle (control) or Bdnf. Data points represent the normalized number of TH+ neurons per well; VTA=12-28 & SNc=12-28 from 4 independent cultures. Statistics: Mann-Whitney U test with Bonferroni correction. **D**) Mean axon length per neuron normalized by the VTA control condition after treatment with vehicle (control) or Bdnf. Data points represent the normalized mean axon length per neuron per well; VTA=12-28 & SNc=12-28 from 4 independent cultures. Statistics: two-way ANOVA with Sidak post hoc test. **E**) Mean dendrite length per neuron normalized by the VTA control condition after treatment with vehicle (control) or Bdnf. Data points represent the normalized mean dendrite length per neuron per well; VTA=12-28 & SNc=12-28 from 4 independent cultures. Statistics: two-way ANOVA with Sidak post hoc test. **F**) Representative immunofluorescence images of TH (green) and MAP2 (red) signals of 3 DIV SNc DA neurons under control condition (top) or after netrin-1 treatment (100 ng/mL) (bottom), cells were treated at 0 DIV. Scale bar: 100 µm. **G**) Number of TH+ neurons with an arbor per well normalized by the VTA control condition after treatment of vehicle (control) or netrin-1. Data points represent the normalized number of TH+ neurons per well; VTA=9-12 & SNc=9-12 from 3 independent cultures. Statistics: two-way ANOVA. Non significant (Ns). **H**) Mean axon length per neuron normalized by the VTA control condition after treatment of vehicle (control) or netrin-1. Data points represent the normalized mean axon length per neuron per well; VTA=9-12 & SNc=9-12 from 3 independent cultures. Statistics: two-way ANOVA with Sidak post hoc test. **I)** Mean dendrite length per neuron normalized by the VTA control condition after treatment of vehicle (control) or netrin-1. Data points represent the normalized mean dendrite length per neuron per well; VTA=9-12 & SNc=9-12 from 3 independent cultures. Statistics: two-way ANOVA with Sidak post hoc test. **J-L**) Cells were treated with tetrodotoxin (TTX) or vehicle (Veh) at 0 DIV and with Bdnf or Veh at 1 DIV. **J**) Number of TH+ neurons with an arbor per coverslip normalized by the VTA control condition after treatment with the vehicle (control), TTX, Bdnf, or TTX + Bdnf. Data points represent the normalized number of TH+ neurons per coverslip; VTA=11-12 & SNc=11-12 from 3 independent cultures. Statistics: two-way ANOVA with Tukey’s post hoc test. **K**) Mean axon length per neuron normalized by the VTA control condition after treatment with the vehicle (control), TTX, Bdnf, or TTX + Bdnf. Data points represent the normalized mean axon length per neuron per coverslip; VTA=11-12 & SNc=11-12 from 3 independent cultures. Statistics: two-way ANOVA with Tukey’s post hoc test. **L**) Mean dendrite length per neuron normalized by the VTA control condition after treatment with the vehicle (control), TTX, Bdnf, or TTX + Bdnf. Data points represent the normalized mean dendrite length per neuron per coverslip; VTA=11-12 & SNc=11-12 from 3 independent cultures. Statistics: Mann-Whitney U test with Bonferroni correction. In all graphs the total length of arbor per coverslip is normalized by the number of TH+ neurons with an arbor. For all graphs, bars show the mean ± SEM.

Addition of recombinant Bdnf in our cultures induced an increase in the number of TH+ neurons, with a statistically significant difference only for the VTA (**Fig. 4C**). The total population of DAPI+ cells was not significantly changed (**Fig. S2B**). Treatment with Bdnf also caused an increase in total axon length for both VTA and SNc DA neurons (**Fig. 4D**). In these experiments, and as previously reported (Pacelli et al., 2015), we found that SNc DA neurons developed a broader axonal arbor compared to VTA DA neurons in both conditions (**Fig. 4D**). Interestingly, the axonal arbor size of Bdnf-treated VTA DA neurons was comparable in size to that of untreated SNc DA neurons (**Fig. 4D**). The dendritic arbor of SNc DA neurons was also increased by Bdnf, with no significant effect for VTA DA neurons (**Fig. 4E**). Overall, Bdnf treatment had a positive effect on the number of TH+ neurons and the arbor size, especially in SNc DA neurons for the dendritic arbor.

Treatment of neurons with netrin-1 (**Fig. 4F**) did not change TH+ or DAPI+ cell counts (**Fig. 4G, Fig. S2C**). However, netrin-1 induced a robust elevation of axonal arbor size in SNc DA neurons (**Fig. 4H**) and a more modest increase in dendritic size (**Fig. 4I**), with no significant change in VTA DA neurons. A two-way ANOVA analysis confirmed a statistically significant interaction between the effects of netrin-1 treatment and neuronal populations on axonal arbor size (F (1, 38) = 4.365, p=0.0434). Together these results reveal that netrin-1 preferentially affects the axonal more than the dendritic compartment of SNc DA neurons, in line with the higher expression of Dcc in these cells.

If the firing of early postnatal DA neurons contributes to maintaining neuronal survival and entraining axon growth through autocrine release of factors such as Bdnf or netrin-1, we can hypothesize that the effects of TTX should be rescued by these proteins. Here we tested this possibility using Bdnf. We treated the cultures at 0 DIV with TTX, followed by Bdnf treatment at 1 DIV. We found that Bdnf treatment prevented the decrease in the number of both VTA and SNc DA neurons (**Fig. 4J**). We also found that Bdnf prevented most of the decrease in axonal arbor size induced by TTX in SNc DA neurons (**Fig. 4K**). No notable changes in dendritic size (**Fig. 4L**) or in total cell populations (**Fig. S2D**) were observed in these experiments.

In the present set of experiments (**Figs. 4J-K**), it should be noted that the effects of Bdnf on survival and axon growth were more modest than in the initial experiments (**Figs. 4C-D**). This is likely to result from the fact that Bdnf was added at 1 DIV instead of on the day of plating, therefore the incubation time was also different.

### A critical role for glial cells in supporting the axonal growth of postnatal DA neurons

In addition to cell-intrinsic factors, such as activity-dependent trophic factor release, previous work on other neuronal populations has revealed an important role of glial cells in supporting axonal growth and maturation (Christopherson et al., 2005; Clarke and Barres, 2013; Rigby et al., 2020). As the postnatal culture model used here includes a confluent monolayer of supporting glial cells, we tested the hypothesis that plating FACS-purified DA neurons without this glial cell monolayer would reduce axonal growth at 3 DIV.

We found that although glia-free cultures greatly impacted the morphology of postnatal VTA or SNc DA neurons (**Fig. 5A**), there was no decrease in the total number of TH+ DA neurons (**Fig. 5B**). On the contrary, there was a modest increase in the number of SNc DA neurons. It was striking that many neurons grown in glia-free condition showed no clearly identifiable axonal process (**Fig. 5A**, middle panel). Therefore, in a separate analysis, we examined the number of TH+ neurons endowed with detectable neuronal processes (**Fig. 5C**) and calculated the proportion of DA neurons with an arbor (**Fig. 5D**). We observed that the number of TH+ neurons containing an arbor was reduced in the glia-free condition for VTA DA neurons but unchanged for SNc DA neurons (**Fig. 5C**). Together, the observations in figure 5B and 5C reveal that while almost all TH+ DA neurons included an axon under control condition, this proportion was drastically reduced by the absence of glia, for both VTA and SNc DA neurons (**Fig. 5D**). Glial cells could promote the axonal development of DA neurons through both secreted and contact-dependent factors. To estimate the relative contribution of secreted factors, a subset of experiments without glial cells were performed with added glial-conditioned medium. It was apparent that factors secreted by glial cells were able to rescue a large component of axonal growth by both VTA and SNc DA neurons (**Fig. 5A**, right panel). Qualitatively, the axonal arborization in the glia-free condition with conditioned medium, was simpler than the normal condition, with axonal branches that are more linear. Quantification of total axon length revealed that while glial-free condition drastically reduced axon length for both VTA and SNc DA neurons, glial-conditioned medium rescued close to 50% of the axon length (**Fig. 5E**). The total number of DAPI+ cells was similar for VTA and SNc cultures in these experiments (**Fig. S2E**).

**Figure 5:**
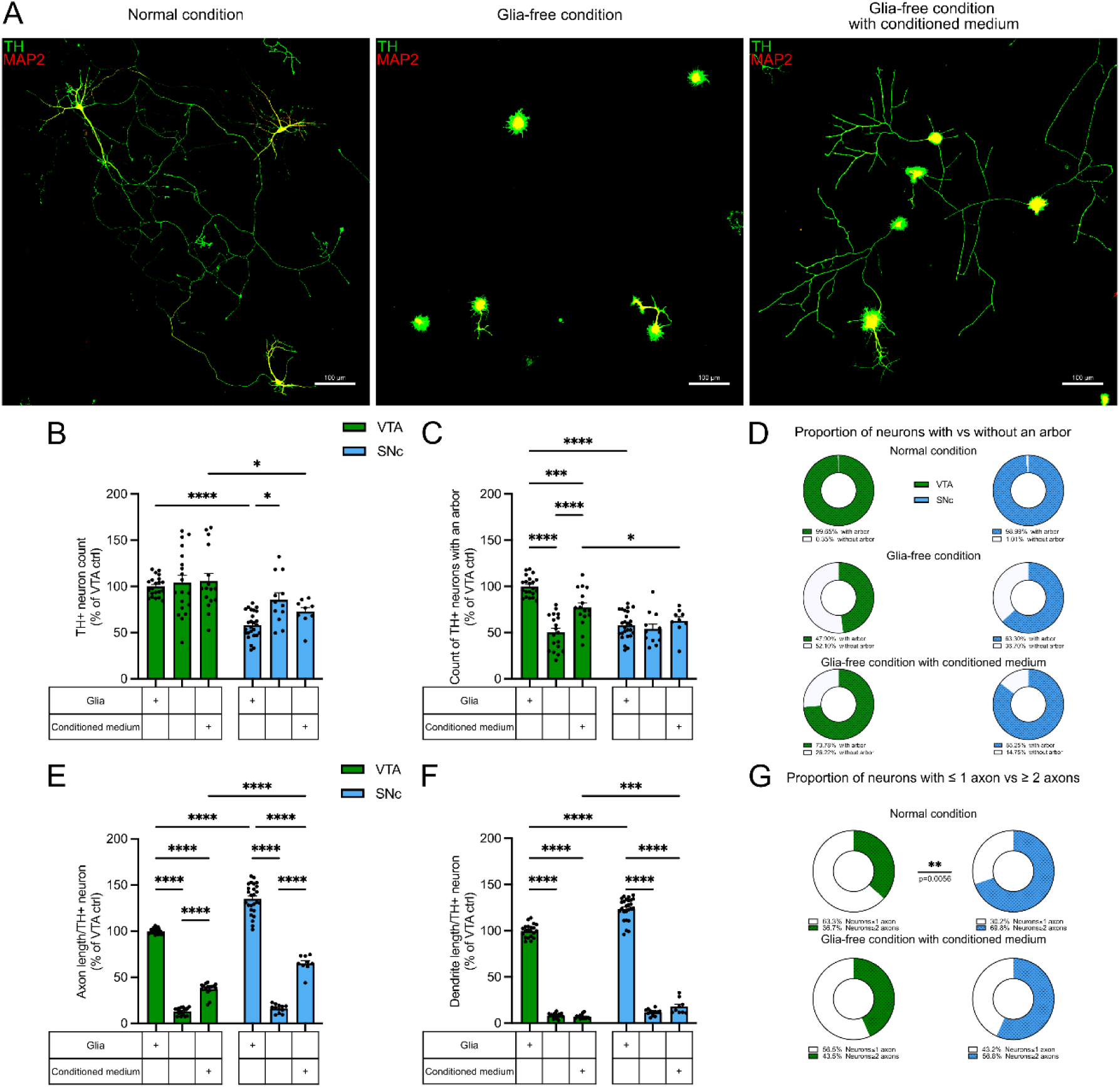
Axonal growth of postnatal DA neurons requires contact-dependent and secreted signals provided by glial cells. **A**) Representative immunofluorescence images of the tyrosine hydroxylase (TH) (green) and microtubule-associated protein 2 (MAP2) (red) signals of FACS-purified substantia nigra pars compacta (SNc) dopamine (DA) at 3 days *in vitro* (DIV) in the different culture conditions. Scale bar: 100 µm. **B**) Number of TH+ neurons per coverslip normalized by the ventral tegmental area (VTA) normal condition (control condition, first column). Data points represent the normalized total number of TH+ neurons per coverslip; VTA=16-21 & SNc=9-26 from 3-6 independent cultures. Statistics: Mann-Whitney U test with Bonferroni correction. **C**) Number of TH+ neurons with an arbor per coverslip normalized by the VTA normal condition. Data points represent the normalized number of TH+ neurons with an arbor per coverslip; VTA=16-21 & SNc=9-26 from 3-6 independent cultures. Statistics: two-way ANOVA with Tukey’s multiple comparisons test. **D**) Pie charts representing the average proportion of neurons with or without an arbor for each condition; VTA=16-21 & SNc=9-26 from 3-6 independent cultures. **E**) Mean axon length normalized by the VTA normal condition. Data points represent the normalized mean axon length per TH+ neurons per coverslip; VTA=16-21 & SNc=9-26 from 3-6 independent cultures. Statistics: two-way ANOVA with Tukey’s multiple comparisons test. **F**) Mean dendrite length normalized by the VTA normal condition. Data points represent the normalized mean dendrite length per TH+ neurons with an arbor per coverslip; VTA=16-21 & SNc=9-26 from 3-6 independent cultures. Statistics: two-way ANOVA with Tukey’s multiple comparisons test. **G**) Pie charts representing the proportion of neurons with ≤ 1 axon or ≥ 2 axons under normal condition and glia-free condition with conditioned medium; VTA=46-49 neurons & SNc=44-53 neurons were manually evaluated from 3 independent cultures. Statistics: Fisher’s exact test with Bonferroni correction. In all graphs, the total length of arbor per coverslip is divided by the number of TH+ neurons with an arbor. For all graphs, bars show the mean ± SEM.

A two-way ANOVA revealed that there was a statistically significant interaction between the effects of culture conditions and neuronal populations on axonal arbor (F (2, 97) = 26.02, p <0.0001), most likely because of the larger rescue seen for SNc neurons. In stark difference to the partial axonal rescue, dendritic length was not rescued by glial-conditioned medium (**Fig. 5F**), suggesting that glial cells promote dendritic development or maintenance through contact-dependent signals. A two-way ANOVA nonetheless identified a statistically significant interaction between the effects of culture conditions and neuronal populations on dendritic arbor (F (2, 97) = 16.95, p <0.0001), most likely due to the larger dendritic arbors seen in SNc compared to VTA DA neurons.

During the course of these experiments, a striking observation was that a subset of DA neurons contained more than one independent axon emanating from the cell body or a major dendrite. Although the existence of juvenile neurons with more than one axon has previously been reported (Yoshimura et al., 2005; Guo et al., 2007; Barnes and Polleux, 2009), we opted to quantify the proportion of neurons with this characteristic for both VTA and SNc DA neurons and determine the impact of glial-conditioned medium. We distinguished between two categories of neurons: those with 1 axon or no axon, and those with ≥ 2 axons. Under normal condition, approximately 2-fold more SNc DA neurons had ≥ 2 axons compared to VTA DA neurons (SNc: 69.8%; VTA: 36.7%) (**Fig. 5G**). No significant difference between VTA and SNc neurons was detected in the glia-free condition with glial-conditioned medium (**Fig. 5G**). Together these results suggest that glial cells play a critical role in the development or maintenance of the axonal arbor of DA neurons and that a component of this support comes from secreted factors.

### Cortical and mesencephalic glial cells differentially impact the axonal development of DA neurons

The standard protocol used to culture DA neurons in the previous experiments includes glial cells of cortical origin (Denis et al., 2026a). Subregional differences in the properties and functions of glial cells are increasingly recognized, and very little is presently known regarding their effects on DA neurons (Kostuk et al., 2019). We therefore tested the hypothesis that glial cells from the cell body region of SNc or VTA neurons may differentially impact axonal arbor development compared to cortical glia. For these experiments, we again used FACS-purified DA neurons to remove all other cells from the tissue block (i.e. non-DA neurons and glial cells) (**Fig. 6A**). Globally we found that even if the same number of DA neurons was seeded, the survival of SNc DA neurons in these experiments was inferior to that of VTA DA neurons (**Fig. 6B**). This observation is in line with previous work demonstrating the increased vulnerability of SNc DA neurons compared to VTA DA neurons. For both populations, more DA neurons survived when they were seeded on SN or VTA glia compared to cortical glia, suggesting that glial cells from these regions provide more pro-survival signals (**Fig. 6B**). The total DAPI+ cell count for the SN glia condition tended to be lower than for the VTA or cortical glia conditions (**Fig. S2F**).

**Figure 6:**
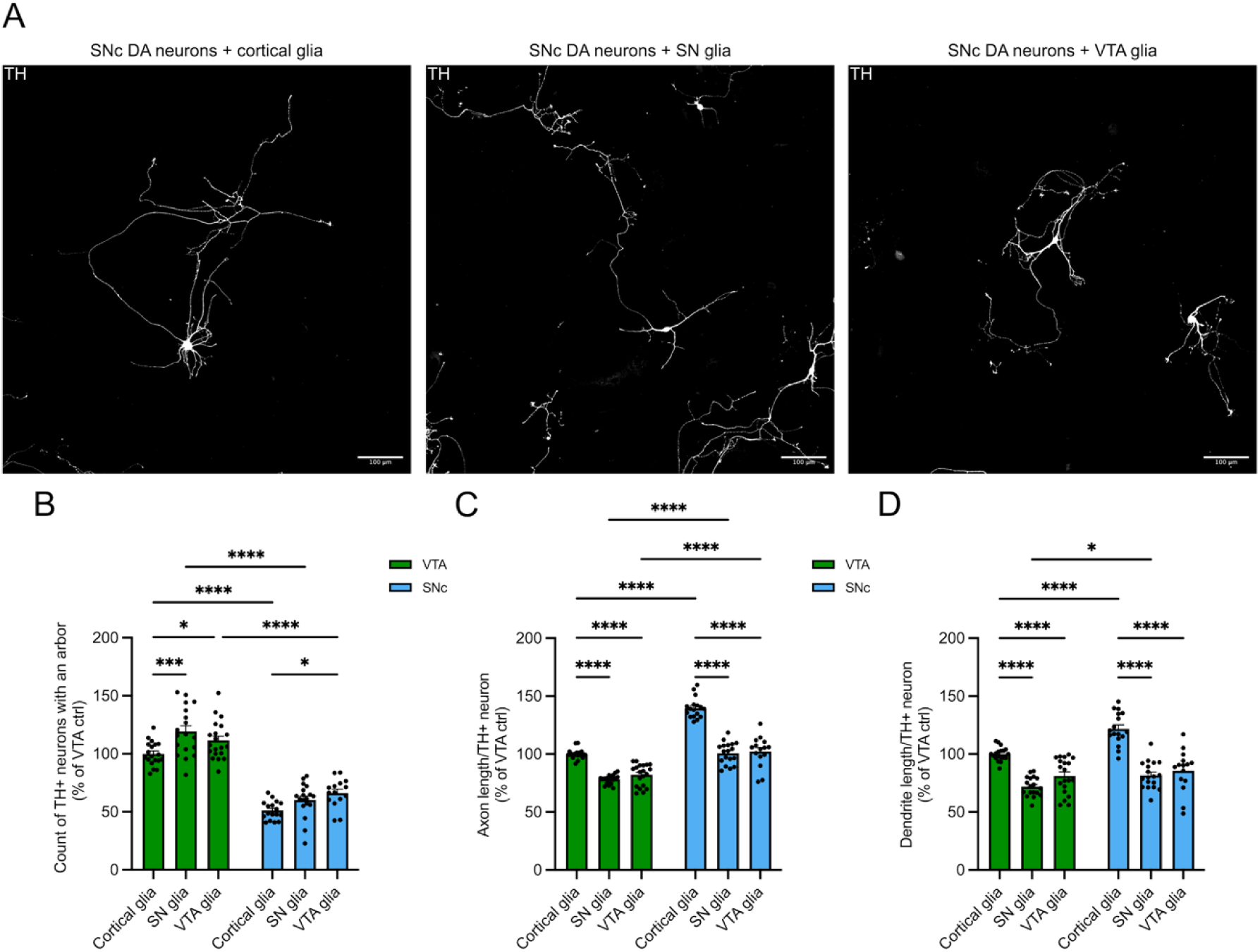
Cortical glial cells promote better axon growth by DA neurons compared to SN and VTA glia. **A**) Representative immunofluorescence images of the tyrosine hydroxylase (TH) (green) and microtubule-associated protein 2(MAP2)/neuronal nuclei (NeuN) (red) signals of FACS-purified substantia nigra pars compacta (SNc) dopamine (DA) at 3 days *in vitro* (DIV) in the different glia conditions. Scale bar: 100 µm. **B**) Number of TH+ neurons with an arbor per coverslip normalized by the ventral tegmental area (VTA) control condition (cortical glia). Data points represent the normalized number of TH+ neurons with an arbor per coverslip; VTA=18-20 & SNc=15-18 from 4 independent cultures. Statistics: two-way ANOVA with Tukey’s multiple comparisons test. **C**) Mean axon length normalized by the VTA control condition. Data points represent the normalized mean axon length per TH+ neurons per coverslip; VTA=18-20 & SNc=15-18 from 4 independent cultures. Statistics: two-way ANOVA with Tukey’s multiple comparisons test. **D**) Mean dendrite length normalized by the VTA control condition. Data points represent the normalized mean dendrite length per TH+ neurons with an arbor per coverslip; VTA=18-20 & SNc=15-18 from 4 independent cultures. Statistics: two-way ANOVA with Tukey’s multiple comparisons test. In all graphs the total length of arbor per coverslip is normalized by the number of TH+ neurons with an arbor. For all graphs, bars show the mean ± SEM.

Quantification of axonal arbor size revealed that axonal arbor development was superior for conditions using cortical glia compared to SN or VTA glia, with a very similar tendency for VTA and SNc neurons across the different conditions (**Fig. 6C**). A two-way ANOVA revealed a significant interaction between the region of origin of the neuron and the region of origin of the glial cells, on the axonal arbor (F (2, 101) = 13.55, p<0.0001). This is likely to be due to the modestly higher impact of cortical glia on SNc DA neurons compared to VTA neurons. A globally similar effect was observed for dendritic growth, with cortical glia supporting more extensive dendritic growth compared to SN or VTA glia (**Fig. 6D**).

### Impact of striatal target cells on the axonal arbor of DA neurons

Considering that the axonal arbor of DA neurons is predominantly found in the striatum, we next tested the hypothesis that glial cells or other target cells found in this region of the brain act as regulators of postnatal axonal arbor development. We first examined the impact of striatal glial cells on the axonal development of FACS-purified DA neurons (**Fig. 7A**). The survival of both SNc and VTA DA neurons was found to be similar on striatal and cortical glia (**Fig. 7B**). However, the total number of DAPI+ cells was significantly higher in the striatal glia condition (**Fig. S2G**). This is likely due to the fact that striatal astrocytes proliferate at a faster rate than those from the cortex, as previously suggested (Cragnolini et al., 2018). Axonal arbor development was next examined. The results revealed that striatal glia were less effective at promoting axonal growth compared to cortical glia, with a significant decrease detected for SNc DA neurons (**Fig. 7C**). Similarly, the dendritic arbor of SNc DA neurons was less developed when growing on top of striatal glia compared to cortical glia (**Fig. 7D**).

**Figure 7:**
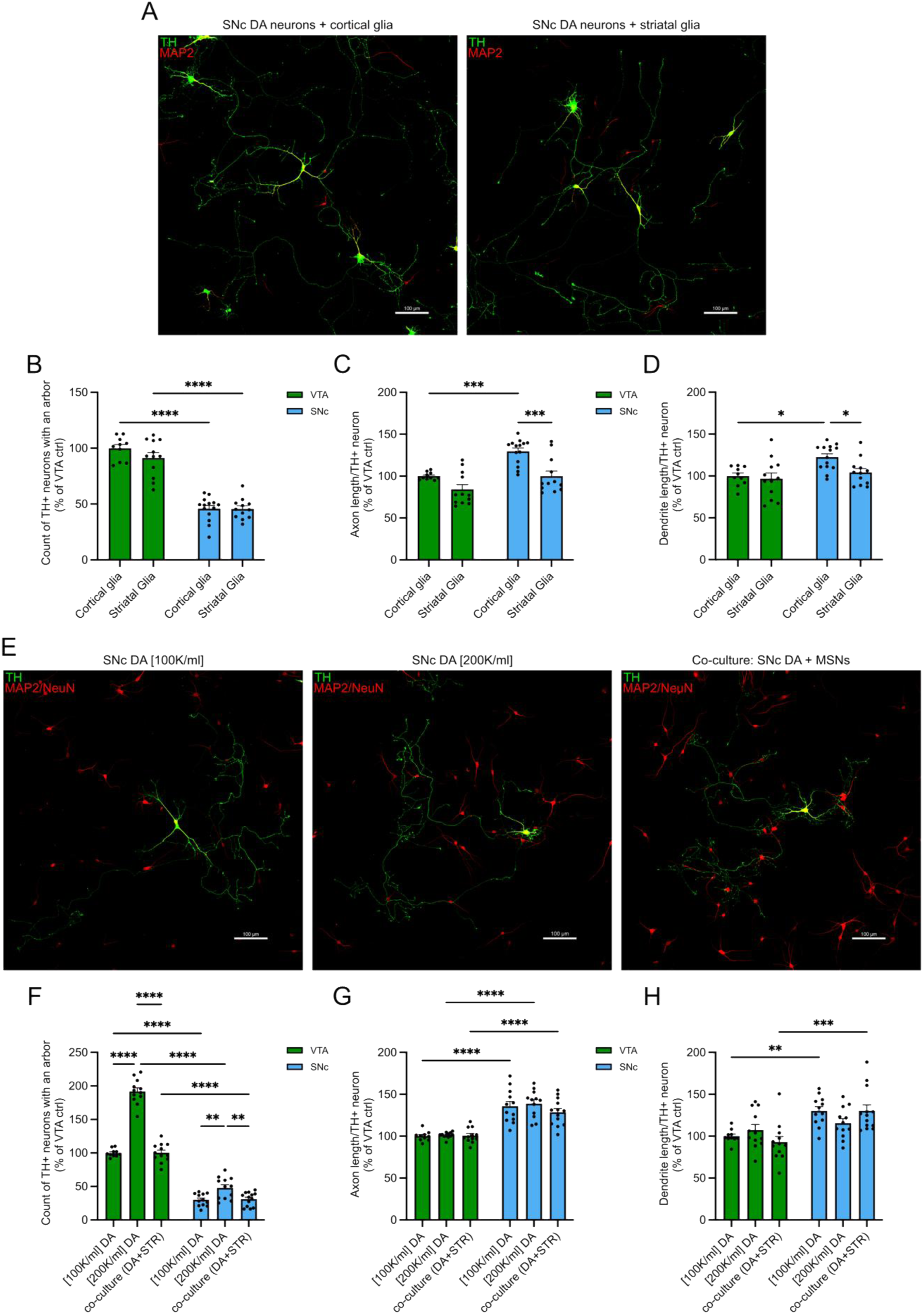
Striatal target cells do not promote axon growth by DA neurons. **A**) Representative immunofluorescence images of the tyrosine hydroxylase (TH) (green) and microtubule-associated protein 2 (MAP2) (red) signals of FACS-purified substantia nigra pars compacta (SNc) dopamine (DA) neurons at 3 days *in vitro* (DIV) with cortical (left) or striatal (right) glia. Scale bar: 100 µm. **B**) Number of TH+ neurons with an arbor per coverslip normalized by the ventral tegmental area (VTA) control condition (cortical glia). Data points represent the normalized number of TH+ neurons with an arbor per coverslip; VTA=10-12 & SNc=12-14 from 3 independent cultures. Statistics: two-way ANOVA with Sidak post hoc test. **C**) Mean axon length normalized by the VTA control condition. Data points represent the normalized mean axon length per TH+ neurons per coverslip; VTA=10-12 & SNc=12-14 from 3 independent cultures. Statistics: two-way ANOVA with Sidak post hoc test. **D**) Mean dendrite length normalized by the VTA control condition. Data points represent the normalized mean dendrite length per TH+ neurons with an arbor per coverslip; VTA=10-12 & SNc=12-14 from 3 independent cultures. Statistics: two-way ANOVA with Sidak post hoc test. **E**) Representative immunofluorescence images of the TH (green) and MAP2/NeuN (red) signals of SNc DA neurons at 3 DIV at a concentration of 100K cells/mL (left), 200K cells/mL (middle) and a co-culture of SNc DA neurons with dorsal striatum cells (right). Scale bar: 100 µm. **F**) Number of TH+ neurons with an arbor per coverslip normalized by the VTA control condition (DA neurons at 100K cells/mL). Data points represent the normalized number of TH+ neurons with an arbor per coverslip; VTA=10-12 & SNc=12-13 from 3 independent cultures. Statistics: two-way ANOVA with Tukey’s multiple comparisons test. **G**) Mean axon length normalized by the VTA control condition. Data points represent the normalized mean axon length per TH+ neurons per coverslip; VTA=10-12 & SNc=12-13 from 3 independent cultures. Statistics: two-way ANOVA with Tukey’s multiple comparisons test. **H**) Mean dendrite length normalized by the VTA control condition. Data points represent the normalized mean dendrite length per TH+ neurons with an arbor per coverslip; VTA=10-12 & SNc=12-13 from 3 independent cultures. Statistics: Mann-Whitney U test with Bonferroni correction. In every graph, the total length of arbor per coverslip is normalized by the number of TH+ neurons with an arbor. All data are normalized by the control condition of the VTA group (first column in the graphs). All bar graphs show mean ± SEM.

Finally, considering that neurons also have the capacity to release factors that may affect the function and structure of surrounding neurons (Goodman et al., 1996; Gottschalk et al., 1998), we examined the contribution of target striatal neurons. To evaluate this, a 50:50 mixture of striatal and VTA or SNc neurons was cultured together with cortical glia and examined at 3 DIV (**Fig. 7E**). As a control, a condition with a two-fold increase in the number of DA neurons was also included (200 000 cells per mL condition). Results showed that while increased quantities of plated DA neurons led to the predicted increase in DA neuron number, co-culture with striatal neurons did not alter the survival of VTA or SNc DA neurons (**Fig. 7F**). Strikingly, neither axonal nor dendritic development were altered by co-culture with striatal neurons (**Figs. 7G-H**). However, as expected, the axonal arbor of SNc DA neurons was larger compared to that of VTA DA neurons (**Fig. 7G**). The total count of DAPI+ cells in these experiments was slightly higher for the striatal co-culture condition compared in the SNc cultures (**Fig. S2H**). Together, these results show that although the striatum is known to contain a range of guidance cues that act on the axons of DA neurons, cells in this tissue, at least *in vitro*, do not provide any additional signals driving axonal arbor growth.

## Discussion

The present study provides a new foundation on which to build a better understanding of some of the key signals and actors regulating the development of the axonal arborization of DA neurons. The results presented confirm and extend the results of previous studies. We took advantage of a well-validated primary postnatal co-culture model to examine the contribution of cell-intrinsic and cell-extrinsic mechanisms. Using this model, we show that SNc DA neurons have a faster rate of arbor growth compared to VTA DA neurons, with a striking difference already clear at 3 DIV. We found that this faster growth rate was associated with increased axonal branching complexity and with the formation of a larger number of endpoints. We also provide support for an important contribution of activity-dependent mechanisms in driving axonal growth and further reveal that secreted and contact-dependent signals provided by glial cells play a key role in regulating axonal branching and development. Globally, our findings support a model in which a cell-autonomous developmental program, sculpted by extrinsic signals provided by glial cells drives axonal growth in postnatal midbrain DA neurons.

We found that blocking neuronal firing using TTX led to a reduced axonal arborization size for both VTA and SNc DA neurons. A likely hypothesis to explain this observation is that in developing DA neurons, pacemaker firing promotes the autocrine release of neurotrophic factors, which drive both survival and axon growth. This hypothesis is supported by similar observations made in other systems (Zhang and Poo, 2001; Schonfeld-Dado and Segal, 2009). Bdnf and netrin-1 are interesting messengers that could be involved in such autocrine signals (Cheng et al., 2011; Jasmin et al., 2020). Bdnf is known to help survival and neurite outgrowth in multiple types of neurons including DA neurons (Hyman et al., 1991; Labelle and Leclerc, 2000). Similarly, netrin-1 is a known guidance factor involved in the plasticity of many circuits during development (Serafini et al., 1994), including those implicating DA neurons (Flores et al., 2005; Lin et al., 2005; Xu et al., 2010). In keeping with this general hypothesis, we observed that TTX produced effects opposite to those induced by Bdnf and netrin-1. Our observation that Bdnf can rescue the TTX-induced decrease in axon growth provides support for this hypothesis of a key role of activity-dependent release of autocrine factors supporting axon growth. Intriguingly, we observed that SNc DA neurons treated with TTX show an axonal arbor size which is similar to that of untreated VTA DA neurons. A possible explanation for this observation is that axon growth in SNc neurons is more tightly regulated by activity-dependent trophic factor release, perhaps in part due to higher expression of trophic factor receptors, increased release of neurotrophic factors or to a higher basal firing rate. Although our electrophysiological observations disprove the latter hypothesis, our RNAseq observations provide support for the first possibility by showing higher expression of *Dcc* and of *Bdnf*. It should be noted that in experiments where we attempted to rescue the effect of TTX by adding exogenous Bdnf, we were not able to observe a complete rescue. A possible explanation is that pacemaker firing promotes axon growth through the synergistic effect of multiple growth factors in addition to Bdnf, including netrin-1 and perhaps others. Further experiments will be required to test this possibility. A limitation of the experiments carried out with TTX is that this pharmacological approach could also have influenced axonal growth in DA neurons through indirect mechanisms implicating other cells. More cell-specific approaches such as chemogenetic inhibition would be needed to resolve this issue.

Another intriguing observation made in the present study is the drastic impairment in axonal development induced by growing DA neurons in the absence of glial cells. This was accompanied by a paradoxical increase in the number of SNc DA neurons. Although unexplained at the present time, we can speculate that the severe decrease in axonal arbor size could have drastically reduced the energy burden linked to axonal complexity, in keeping with previous work demonstrating links between axonal arbor size, energy production, oxidative stress and resilience in DA neurons (Pissadaki and Bolam, 2013; Pacelli et al., 2015). The glial-dependent axon growth in postnatal DA neurons observed in the present study appears to be at least partly driven by secreted glial messengers, as suggested by the partial rescue by glial conditioned medium. Further work is needed to identify which messengers released by glia are the most critical. Interestingly, transcriptomic data suggests that astrocytes are capable of releasing netrin-1 (Podjaski et al., 2015; Yao et al., 2020), which could therefore be a possible candidate. The present work also revealed that glial cells appear to be major drivers of dendritic development in postnatal DA neurons. This mechanism seems to be mostly dependent on signals provided through cell-cell interactions with glial cells. The specific signals involved remain to be examined. Our observation of the inability of factors secreted by glia to rescue dendritic development in DA neurons is partially at odds with previous work in other neuronal types suggesting that signals secreted by glia can impact dendrites (Ye et al., 2007; Ikeuchi et al., 2009; Clarke and Barres, 2013). We can speculate that postnatal DA neurons from the midbrain could be more dependent on glial signals than embryonic DA neurons, consistent with previous work (Takeshima et al., 1994).

In addition to highlighting an important role of glial cells in regulating axon growth by DA neurons, our work also argues for regional differences in the ability of glial cells to influence the development of DA neurons, with a stronger capacity of cortical glia to promote axonal growth and of mesencephalic glia to improve neuronal survival. One of the few studies that previously investigated SN and VTA astrocytes separately showed that VTA astrocytes are more protective for DA neurons exposed to the neurotoxin MPP+ compared to SN astrocytes (Kostuk et al., 2019). Our conclusions are also in keeping with other previous studies showing for example that homotypic cultures improve neuronal survival compared to heterotypic cultures (Chamak et al., 1987; Rousselet et al., 1988; O’Malley et al., 1991). In the present study, why cortical glia promoted axonal development but was not as effective as mesencephalic glia to promote the survival of DA neurons is unclear. Considering the previously raised hypothesis of a negative correlation between axonal complexity and neuronal resilience, it is tempting to suggest that the increased axonal complexity of DA neurons induced by cortical glia leads to increased oxidative stress and increased basal vulnerability.

Based on the effect of mesencephalic glia on the arbor development of DA neurons, we repeated the same type of experiment with striatal glia, a logical choice given that DA neurons develop their axonal arbor in this region.

We found that co-culturing DA neurons with their normal striatal target neurons did not alter the axonal arborization of DA neurons. This observation may be surprising considering that previous work has suggested that striatal neurons can either inhibit (Denis-Donini et al., 1983; Denis-Donini et al., 1984) or enhance the axonal complexity of DA neurons (Manier et al., 1997). It is highly possible that the effect of striatal cells on DA neurons varies as a function of the stages of pre- and postnatal development and further work will be required to resolve this heterogeneity.

Additional work will also be required to identify which signals, either secreted by neurons or glial cells, are responsible for the activity-dependent or glial-dependent messengers regulating axon growth in DA neurons. Identification of the molecular mechanisms, that are the key drivers of axonal growth by DA neurons, is needed to shed light on the origins of the high vulnerability of DA neurons and other highly branched neurons in diseases such as Parkinson’s. A better understanding of the developmental program underlying the hyperbranching phenotype of SNc neurons could lead to new disease-modifying avenues for PD therapy.

**Video 1 legend: Example of a 20h time-lapse video of a 3 DIV SNc DA neuron.**

Time-lapse video of a tdTomato-expressing SNc DA neurons starting at 3 DIV for a period of 20h at two-minute intervals. Scale bar: 100 µm.

## Data Availability Statement

The datasets that support the findings of this study are available in the Supporting information section.

## Author Contributions

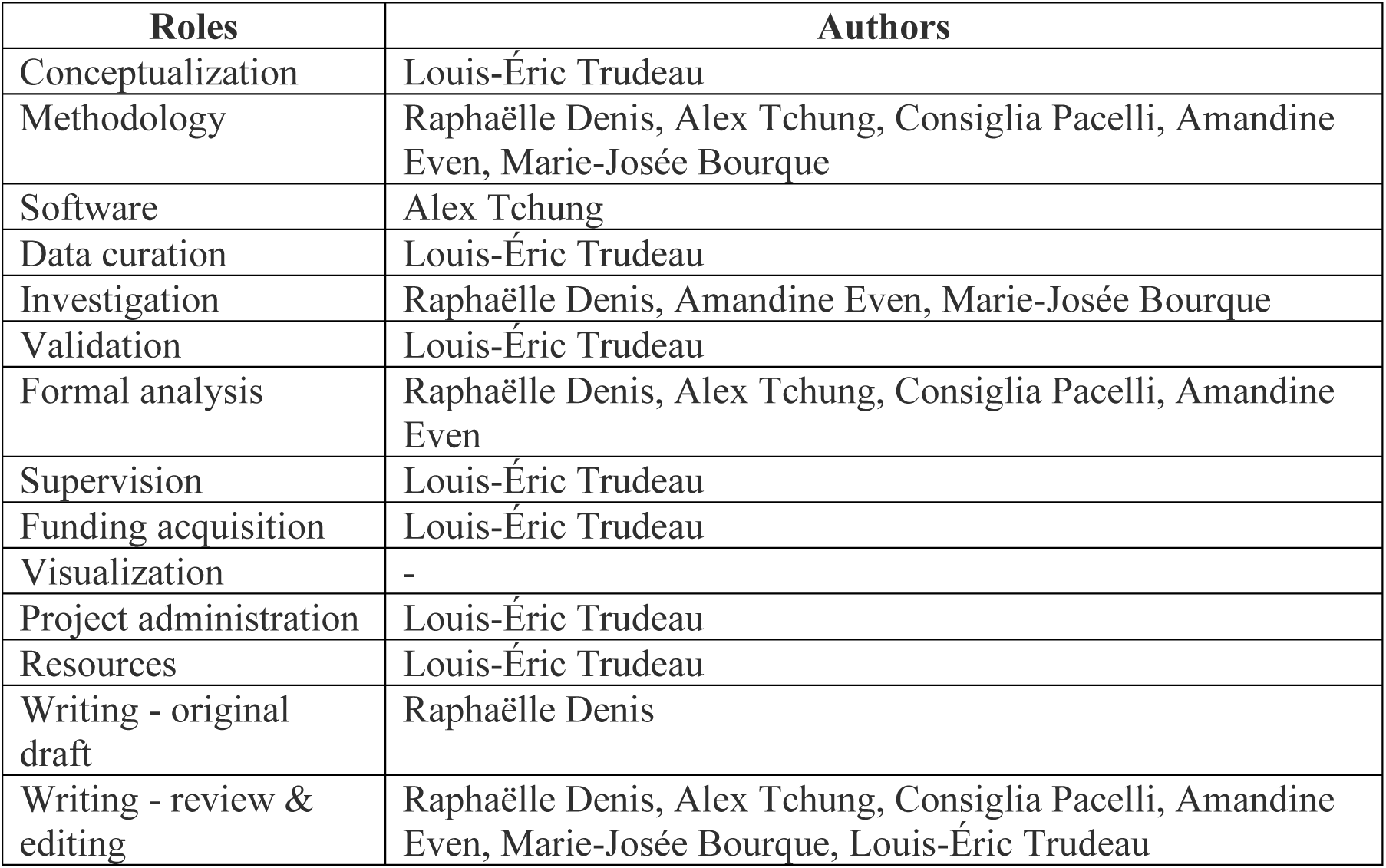

| **Roles** | **Authors** |
|---|---|
| Conceptualization | Louis-Éric Trudeau |
| Methodology | Raphaëlle Denis, Alex Tchung, Consiglia Pacelli, Amandine Even, Marie-Josée Bourque |
| Software | Alex Tchung |
| Data curation | Louis-Éric Trudeau |
| Investigation | Raphaëlle Denis, Amandine Even, Marie-Josée Bourque |
| Validation | Louis-Éric Trudeau |
| Formal analysis | Raphaëlle Denis, Alex Tchung, Consiglia Pacelli, Amandine Even |
| Supervision | Louis-Éric Trudeau |
| Funding acquisition | Louis-Éric Trudeau |
| Visualization | - |
| Project administration | Louis-Éric Trudeau |
| Resources | Louis-Éric Trudeau |
| Writing - original draft | Raphaëlle Denis |
| Writing - review & editing | Raphaëlle Denis, Alex Tchung, Consiglia Pacelli, Amandine Even, Marie-Josée Bourque, Louis-Éric Trudeau |

## Acknowledgments

We wish to thank Véronique Laplante, Nicolas Giguère and Amélie Desrochers for their help with the preparation of cell cultures, data analysis and animal care. We would also like to thank Annie Gosselin and Angélique Bellemare-Pelletier from the IRIC flow cytometry platform for their help with the FACS experiments.

## Abbreviations

AUC: area under the curve
Bdnf: brain-derived neurotrophic factor
Bp: base pair
BSA: bovine serum albumin
CDEA: comité de déontologie de l’expérimentation sur les animaux
Ctrl: control
DA: dopamine
DAT: dopamine transporter
Dcc: deleted in colorectal cancer
DIV: day(s) *in vitro*
eGFP: enhanced green fluorescent protein
EMEM: eagle’s minimum essential medium
FACS: fluorescent-activated cell-sorting
FBS: fetal bovine serum
FPKM: fragments per kilobase of transcript per million mapped reads
MAP2: microtubule-associated protein 2
NA: numerical aperture
NeuN: neuronal nuclei
Ns: non significant
Ntn1: netrin-1
Ntrk2: neurotrophic receptor tyrosine kinase 2
PBS: phosphate-buffered saline
PD: Parkinson’s disease
PFA: paraformaldehyde
RRID: Research Resource Identifier (see scicrunch.org)
ROI: region of interest
SEM: standard error of the mean
SN: substantia nigra
SNc: substantia nigra pars compacta
STR: striatal culture
Syt1: synaptotagmin-1
TH: tyrosine hydroxylase
TTX: tetrodotoxin
Veh: vehicle
VTA: ventral tegmental area

## Bibliography

Arshadi C, Günther U, Eddison M, Harrington KIS, Ferreira TA (2021) SNT: a unifying toolbox for quantification of neuronal anatomy. Nature Methods 18:374–377.

Bäckman CM, Malik N, Zhang Y, Shan L, Grinberg A, Hoffer BJ, Westphal H, Tomac AC (2006) Characterization of a mouse strain expressing Cre recombinase from the 3′ untranslated region of the dopamine transporter locus. genesis 44:383–390.

Barnes AP, Polleux F (2009) Establishment of Axon-Dendrite Polarity in Developing Neurons. Annual Review of Neuroscience 32:347–381.

Chamak B, Fellous A, Autillo-Touati A, Barbin G, Prochiantz A (1987) Are Neuronotrophic Neuron - Astrocyte Interactions Regionally Specified? a. Annals of the New York Academy of Sciences.

Cheng P, Song A, Wong Y, Wang S, Zhang X, Poo M (2011) Self-amplifying autocrine actions of BDNF in axon development. Proceedings of the National Academy of Sciences of the United States of America.

Christopherson KS, Ullian EM, Stokes CCA, Mullowney CE, Hell JW, Agah A, Lawler J, Mosher DF, Bornstein P, Barres BA (2005) Thrombospondins Are Astrocyte-Secreted Proteins that Promote CNS Synaptogenesis. Cell 120:421–433.

Clarke L, Barres BA (2013) Emerging roles of astrocytes in neural circuit development. Nature Reviews Neuroscience.

Cragnolini AB, Montenegro G, Friedman WJ, Mascó DH (2018) Brain-region specific responses of astrocytes to an in vitro injury and neurotrophins. Molecular and Cellular Neuroscience 88:240–248.

Denis R, Bourque M-J, Trudeau L-E (2026a) Primary culture of mouse glial cells v1. Available at: https://www.protocols.io/view/primary-culture-of-mouse-glial-cells-j2n4cqdgx [Accessed September 24, 2026].

Denis R, Bourque M-J, Trudeau L-E (2026b) Primary culture of mouse mesencephalic neurons v1. Available at: https://www.protocols.io/view/primary-culture-of-mouse-mesencephalic-neurons-j2awcqaff [Accessed September 24, 2026].

Denis-Donini S, Glowinski J, Prochiantz A (1983) Specific influence of striatal target neurons on the in vitro outgrowth of mesencephalic dopaminergic neurites: a morphological quantitative study. J Neurosci 3:2292.

Denis-Donini S, Głowiński J, Prochiantz A (1984) Glial heterogeneity may define the three-dimensional shape of mouse mesencephalic dopaminergic neurones. Nature.

Ducrot C, Bourque M, Delmas CVL, Racine A, Guadarrama Bello D, Delignat-Lavaud B, Domenic Lycas M, Fallon A, Michaud-Tardif C, Burke Nanni S, Herborg F, Gether U, Nanci A, Takahashi H, Parent M, Trudeau L (2021) Dopaminergic neurons establish a distinctive axonal arbor with a majority of non-synaptic terminals. The FASEB Journal 35:e21791.

Fasano C, Thibault D, Trudeau L-É (2008) Culture of Postnatal Mesencephalic Dopamine Neurons on an Astrocyte Monolayer. Current Protocols in Neuroscience 44:3.21.1-3.21.19.

Ferrari DC, Mdzomba BJ, Dehorter N, Lopez C, Michel FJ, Libersat F, Hammond C (2012) Midbrain dopaminergic neurons generate calcium and sodium currents and release dopamine in the striatum of pups. Frontiers in Cellular Neuroscience Volume 6–2012 Available at: https://www.frontiersin.org/journals/cellular-neuroscience/articles/10.3389/fncel.2012.00007.

Ferreira TA, Blackman AV, Oyrer J, Jayabal S, Chung AJ, Watt AJ, Sjöström PJ, van Meyel DJ (2014) Neuronal morphometry directly from bitmap images. Nature Methods 11:982–984.

Flores C, Manitt C, Rodaros D, Thompson KM, Rajabi H, Luk KC, Tritsch NX, Sadikot AF, Stewart J, Kennedy TE (2005) Netrin receptor deficient mice exhibit functional reorganization of dopaminergic systems and do not sensitize to amphetamine. Molecular Psychiatry 10:606–612.

Fortin GM, Bourque M-J, Mendez JA, Leo D, Nordenankar K, Birgner C, Arvidsson E, Rymar VV, Bérubé-Carrière N, Claveau A-M, Descarries L, Sadikot AF, Wallén-Mackenzie Å, Trudeau L-É (2012) Glutamate Corelease Promotes Growth and Survival of Midbrain Dopamine Neurons. J Neurosci 32:17477.

Gauthier J, Parent M, Lévesque M, Parent A (1999) The axonal arborization of single nigrostriatal neurons in rats. Brain Research 834:228–232.

Giguère N, Burke Nanni S, Trudeau L-E (2018) On Cell Loss and Selective Vulnerability of Neuronal Populations in Parkinson’s Disease. Frontiers in Neurology 9 Available at: https://www.frontiersin.org/journals/neurology/articles/10.3389/fneur.2018.00455.

Giguère N, Delignat-Lavaud B, Herborg F, Voisin A, Li Y, Jacquemet V, Anand-Srivastava M, Gether U, Giros B, Trudeau L-É (2019) Increased vulnerability of nigral dopamine neurons after expansion of their axonal arborization size through D2 dopamine receptor conditional knockout. PLOS Genetics 15:e1008352.

Goldberg JL (2012) Role of electrical activity in promoting neural repair. Neuroscience Letters 519:134–137.

Goodman LJ, Valverde J, Lim F, Geschwind MD, Federoff HJ, Geller AI, Hefti F (1996) Regulated Release and Polarized Localization of Brain-Derived Neurotrophic Factor in Hippocampal Neurons. Molecular and Cellular Neuroscience 7:222–238.

Gottschalk W, Pozzo-Miller LD, Figurov A, Lu B (1998) Presynaptic Modulation of Synaptic Transmission and Plasticity by Brain-Derived Neurotrophic Factor in the Developing Hippocampus. J Neurosci 18:6830–6839.

Guo W, Jiang H, Gray V, Dedhar S, Rao Y (2007) Role of the integrin-linked kinase (ILK) in determining neuronal polarity. Developmental Biology 306:457–468.

Hegarty SV, Sullivan AM, O’Keeffe GW (2013) Midbrain dopaminergic neurons: A review of the molecular circuitry that regulates their development. Developmental Biology 379:123–138.

Hyman C, Hofer M, Barde Y, Juhasz M, Yancopoulos GD, Squinto SP, Lindsay RM (1991) BDNF is a neurotrophic factor for dopaminergic neurons of the substantia nigra. Nature.

Ibarretxe G, Perrais D, Jaskolski F, Vimeney A, Mulle C (2007) Fast Regulation of Axonal Growth Cone Motility by Electrical Activity. J Neurosci 27:7684–7695.

Icha J, Weber M, Waters JC, Norden C (2017) Phototoxicity in live fluorescence microscopy, and how to avoid it. BioEssays 39:1700003.

Ikeuchi Y, Stegmüller J, Netherton S, Huynh MA, Masu M, Frank D, Bonni S, Bonni A (2009) A SnoN–Ccd1 Pathway Promotes Axonal Morphogenesis in the Mammalian Brain. The Journal of Neuroscience.

Jasmin M, Ahn EH, Voutilainen MH, Fombonne J, Guix C, Viljakainen T, Kang SS, Yu L, Saarma M, Mehlen P, Ye K (2020) Netrin-1 and its receptor DCC modulate survival and death of dopamine neurons and Parkinson’s disease features. The EMBO Journal 40:EMBJ2020105537.

Kapfhammer J, Raper J (1987) Collapse of growth cone structure on contact with specific neurites in culture. J Neurosci 7:201.

Kostuk EW, Cai J, Iacovitti L (2019) Subregional differences in astrocytes underlie selective neurodegeneration or protection in Parkinson’s disease models in culture. Glia.

Kouwenhoven WM, Fortin G, Penttinen A-M, Florence C, Delignat-Lavaud B, Bourque M-J, Trimbuch T, Luppi MP, Salvail-Lacoste A, Legault P, Poulin J-F, Rosenmund C, Awatramani R, Trudeau L-É (2020) VGluT2 Expression in Dopamine Neurons Contributes to Postlesional Striatal Reinnervation. J Neurosci 40:8262.

Labelle C, Leclerc N (2000) Exogenous BDNF, NT-3 and NT-4 differentially regulate neurite outgrowth in cultured hippocampal neurons. Developmental Brain Research.

Lin L, Rao Y, Isacson O (2005) Netrin-1 and slit-2 regulate and direct neurite growth of ventral midbrain dopaminergic neurons. Molecular and Cellular Neuroscience 28:547–555.

Love MI, Huber W, Anders S (2014) Moderated estimation of fold change and dispersion for RNA-seq data with DESeq2. Genome Biology 15:550.

Madisen L, Zwingman TA, Sunkin SM, Oh SW, Zariwala HA, Gu H, Ng LL, Palmiter RD, Hawrylycz MJ, Jones AR, Lein ES, Zeng H (2010) A robust and high-throughput Cre reporting and characterization system for the whole mouse brain. Nature Neuroscience 13:133–140.

Manier M, Cristina N, Chatellard-Causse C, Mouchet P, Herman JP, Feuerstein C (1997) Striatal target-induced axonal branching of dopaminergic mesencephalic neurons in culture via diffusible factors. Journal of Neuroscience Research 48:358–371.

Matsuda W, Furuta T, Nakamura KC, Hioki H, Fujiyama F, Arai R, Kaneko T (2009) Single Nigrostriatal Dopaminergic Neurons Form Widely Spread and Highly Dense Axonal Arborizations in the Neostriatum. J Neurosci 29:444.

Matsushita N, Okada H, Yasoshima Y, Takahashi K, Kiuchi K, Kobayashi K (2002) Dynamics of tyrosine hydroxylase promoter activity during midbrain dopaminergic neuron development. Journal of Neurochemistry 82:295–304.

Ming G, Henley J, Tessier-Lavigne M, Song H, Poo M (2001) Electrical Activity Modulates Growth Cone Guidance by Diffusible Factors. Neuron 29:441–452.

O’Malley EK, Black IB, Dreyfus CF (1991) Local support cells promote survival of substantia nigra dopaminergic neurons in culture. Experimental Neurology.

Pacelli C, Giguère N, Bourque M-J, Lévesque M, Slack RS, Trudeau L (2015) Elevated Mitochondrial Bioenergetics and Axonal Arborization Size Are Key Contributors to the Vulnerability of Dopamine Neurons. Current Biology.

Parent M, Parent A (2006) Relationship between axonal collateralization and neuronal degeneration in basal ganglia. In: Parkinson’s Disease and Related Disorders (Riederer P, Reichmann H, Youdim MBH, Gerlach M, eds), pp 85–88. Vienna: Springer Vienna.

Pissadaki EK, Bolam JP (2013) The energy cost of action potential propagation in dopamine neurons: clues to susceptibility in Parkinson’s disease. Frontiers in Computational Neuroscience 7 Available at: https://www.frontiersin.org/journals/computational-neuroscience/articles/10.3389/fncom.2013.00013.

Podjaski C, Alvarez JI, Bourbonniere L, Larouche S, Terouz S, Bin JM, Lécuyer M-A, Saint-Laurent O, Larochelle C, Darlington PJ, Arbour N, Antel JP, Kennedy TE, Prat A (2015) Netrin 1 regulates blood–brain barrier function and neuroinflammation. Brain 138:1598–1612.

Prestoz L, Jaber M, Gaillard A (2012) Dopaminergic axon guidance: which makes what? Frontiers in Cellular Neuroscience.

Raper JA, Kapfhammer JR (1990) The enrichment of a neuronal growth cone collapsing activity from embryonic chick brain. Neuron 4:21–29.

Reyes S, Fu Y, Double KL, Cottam V, Thompson LH, Kirik D, Paxinos G, Watson C, Cooper HM, Halliday GM (2013) Trophic factors differentiate dopamine neurons vulnerable to Parkinson’s disease. Neurobiology of Aging 34:873–886.

Rigby MJ, Gomez TM, Puglielli L (2020) Glial Cell-Axonal Growth Cone Interactions in Neurodevelopment and Regeneration. Frontiers in Neuroscience Volume 14–2020 Available at: https://www.frontiersin.org/journals/neuroscience/articles/10.3389/fnins.2020.00203.

Rousselet A, Fetler L, Chamak B, Prochiantz A (1988) Rat mesencephalic neurons in culture exhibit different morphological traits in the presence of media conditioned on mesencephalic or striatal astroglia. Developmental Biology.

Schmitz Y, Luccarelli J, Kim M, Wang M, Sulzer D (2009) Glutamate Controls Growth Rate and Branching of Dopaminergic Axons. J Neurosci 29:11973.

Schonfeld-Dado E, Segal M (2009) Activity-dependent survival of neurons in culture: a model of slow neurodegeneration. Journal of Neural Transmission 116:1363–1369.

Serafini T, Kennedy TE, Gaiko MJ, Mirzayan C, Jessell TM, Tessier-Lavigne M (1994) The netrins define a family of axon outgrowth-promoting proteins homologous to C. elegans UNC-6. Cell.

Spitzer NC (2006) Electrical activity in early neuronal development. Nature 444:707–712.

Takeshima T, Shimoda K, Sauve Y, Commissiong JW (1994) Astrocyte-dependent and - independent phases of the development and survival of rat embryonic day 14 mesencephalic, dopaminergic neurons in culture. Neuroscience 60:809–823.

Tepper JM, Trent F, Nakamura S (1990) Postnatal development of the electrical activity of rat nigrostriatal dopaminergic neurons. Developmental Brain Research 54:21–33.

Trudeau L-E, Denis R (2025) Chapter 4 - Anatomy of dopamine neuron projections: Axonal arbors, varicosities, and synapses. In: Handbook of Behavioral Neuroscience (Cragg SJ, Walton ME, eds), pp 37–47. Elsevier. Available at: https://www.sciencedirect.com/science/article/pii/B9780443298677000116.

Van den Heuvel DMA, Pasterkamp RJ (2008) Getting connected in the dopamine system. Progress in Neurobiology 85:75–93.

Xu B, Goldman JS, Rymar VV, Forget C, Lo PS, Bull SJ, Vereker E, Barker PA, Trudeau LE, Sadikot AF, Kennedy TE (2010) Critical Roles for the Netrin Receptor Deleted in Colorectal Cancer in Dopaminergic Neuronal Precursor Migration, Axon Guidance, and Axon Arborization. Neuroscience 169:932–949.

Yao L-L, Hu J-X, Li Q, Lee D, Ren X, Zhang J-S, Sun D, Zhang H-S, Wang Y-G, Mei L, Xiong W-C (2020) Astrocytic neogenin/netrin-1 pathway promotes blood vessel homeostasis and function in mouse cortex. J Clin Invest 130:6490–6509.

Ye B, Zhang Y, Song W, Younger SH, Jan LY, Jan YN (2007) Growing Dendrites and Axons Differ in Their Reliance on the Secretory Pathway. Cell 130:717–729.

Yoshimura T, Kawano Y, Arimura N, Kawabata S, Kikuchi A, Kaibuchi K (2005) GSK-3β Regulates Phosphorylation of CRMP-2 and Neuronal Polarity. Cell 120:137–149.

Zhang LI, Poo M (2001) Electrical activity and development of neural circuits. Nature Neuroscience.

