## Supplementary data for "Cell-intrinsic and extrinsic factors influence the axonal development program of postnatal dopamine neurons"

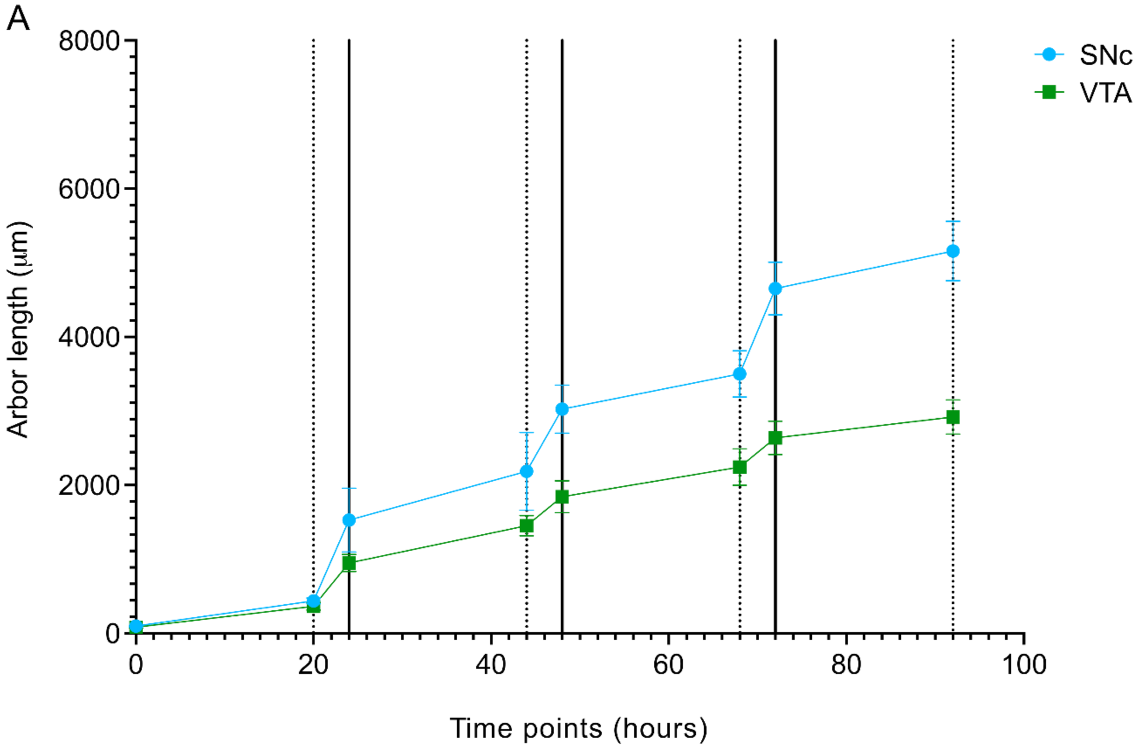


**Figure S1: During a continuous 20h time lapse experiments, growth appeared to be slower, most likely due to phototoxicity.** Graph representing the mean arbor length (µm) per neuron over time (h for every time points (0, 1, 2, 3 DIV) of VTA (green) and SNc (blue) DA neurons. For each time point, the neurons were imaged for 20h at two-minute intervals. The neurons are different for each time point. The dotted lines represent the end of the acquisition of 20h for the given time point, and the solid lines represent the start of the acquisition (different neurons). Data points represent mean ± SEM. 0 DIV: VTA=32 neurons, SNc=28 neurons; 1 DIV: VTA=18, SNc=4; 2 DIV: VTA=25, SNc=13; 3 DIV: VTA=31, SNc=24.

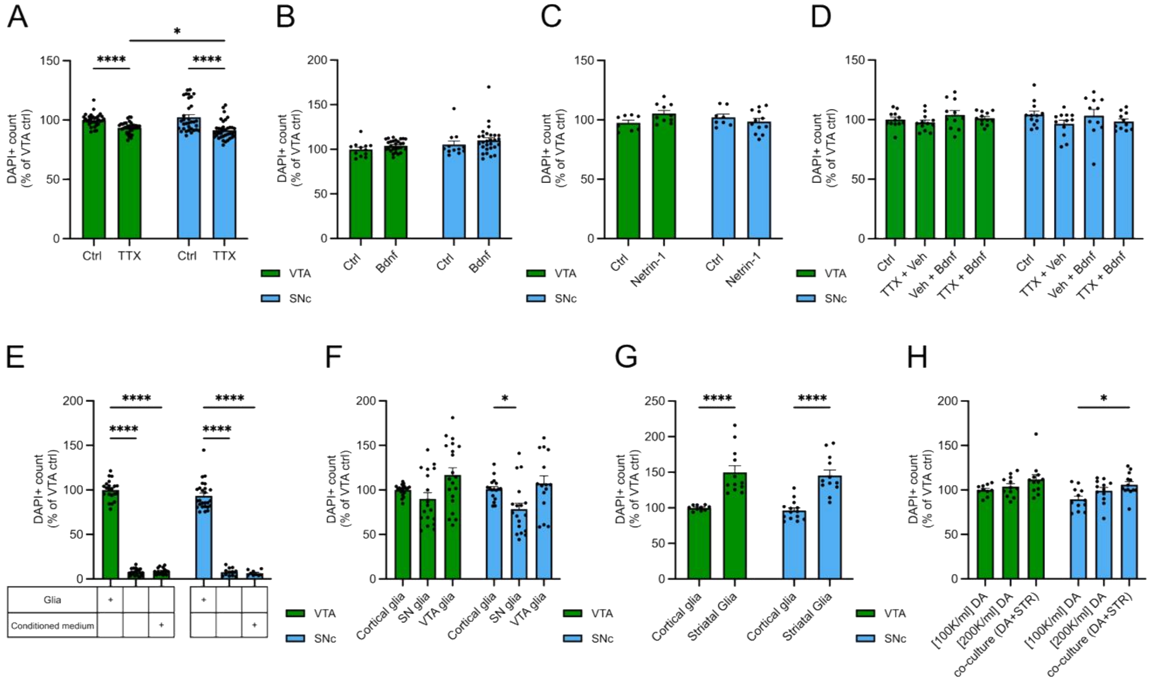


**Figure S2: Assessment of overall cell viability (DAPI+ cells). A**) Number of DAPI+ cells per well normalized by the VTA control condition related to figure 3. Data points represent the normalized number of DAPI+ cells per well; VTA=33-38 & SNc=33-38 from 3 independent cultures. Statistics: Mann-Whitney U test with Bonferroni correction. **B**) Number of DAPI+ cells per well normalized by the VTA control condition related to figure 4. Data points represent the normalized number of DAPI+ cells per well; VTA=12-28 & SNc=12-28 from 4 independent cultures. Statistics: Mann-Whitney U test with Bonferroni correction. **C**) Number of DAPI+ cells per well normalized by the VTA control condition related to figure 4. Data points represent the normalized number of DAPI+ cells per well; VTA=9-12 & SNc=9-12 from 3 independent cultures. Statistics: two-way ANOVA. Non significant (Ns). **D**) Number of DAPI+ cells per coverslip normalized by the VTA control condition related to figure 4. Data points represent the normalized number of DAPI+ cells per coverslip; VTA=11-12 & SNc=11-12 from 3 independent cultures. Statistics: Mann-

Whitney U test with Bonferroni correction. **E**) Number of DAPI+ cells per coverslip normalized by the VTA control condition related to figure 5. Data points represent the normalized number of DAPI+ cells per coverslip; VTA=16-21 & SNc=9-26 from 3-6 independent cultures. Statistics: Mann-Whitney U test with Bonferroni correction. **F**) Number of DAPI+ cells per coverslip normalized by the VTA control condition (cortical glia) related to figure 6. Data points represent the normalized number of DAPI+ cells per coverslip; VTA=18-20 & SNc=15-18 from 4 independent cultures. Statistics: Mann-Whitney U test with Bonferroni correction. **G**) Number of DAPI+ cells per coverslip normalized by the VTA control condition (cortical glia) related to figure 7. Data points represent the normalized number of DAPI+ cells per coverslip; VTA=10-12 & SNc=12-14 from 3 independent cultures. Statistics: Mann-Whitney U test with Bonferroni correction. **H**) Number of DAPI+ cells per coverslip normalized by the VTA control condition (DA neurons at 100K cells/mL) related to figure 7. Data points represent the normalized number of DAPI+ cells per coverslip; VTA=10-12 & SNc=12-13 from 3 independent cultures. Statistics: Mann-Whitney U test with Bonferroni correction.

For all graphs bars show the mean ± SEM.
